# Viral mimicry licenses mRNA cancer vaccine efficacy

**DOI:** 10.64898/2026.12.14.773037

**Authors:** Yu-Chan Chih, Ashley Reid Cahn, Laura Rosenberg, Ares Rocanin Arjo, Bhavya Singh, Ross W. Ward, Guillaume Mestrallet, Alexis Saffon, Neha Karekar, Matthew Brown, Aparna Ananthanarayanan, Siyu Sun, Tim O’Donnell, Daniella Nelson, Hui Xie, Alexander Solovyov, Benjamin Greenbaum, Brian Brown, Nina Bhardwaj, Nicolas Vabret

**Affiliations:** Department of Immunology and Immunotherapy, Icahn School of Medicine at Mount Sinai, New York, NY, USA; Division of Hematology and Oncology, Hess Center for Science & Medicine, Icahn School of Medicine at Mount Sinai, New York, NY, USA; The Marc and Jennifer Lipschultz Precision Immunology Institute, Icahn School of Medicine at Mount Sinai, New York, NY, USA; The Tisch Cancer Institute, Icahn School of Medicine at Mount Sinai, New York, NY, USA; Icahn Genomic Institute, Icahn School of Medicine at Mount Sinai, New York, NY, USA; Human Immune Monitoring Center, Icahn School of Medicine at Mount Sinai, New York, NY, USA; Halvorsen Center for Computational Oncology, Department of Epidemiology and Biostatistics, Memorial Sloan Kettering Cancer Center, New York, NY, USA. Physiology, Biophysics & Systems Biology, Weill Cornell Medicine, New York, NY, USA; The Olayan Center for Cancer Vaccines, Memorial Sloan Kettering Cancer Center, New York, NY, USA

## Abstract

Despite recent advances in mRNA-based vaccines for cancer treatment, clinical responses can be limited due to poor tumor immunogenicity, leading to suboptimal T cell infiltration, expansion, and function in tumors. Epigenetic therapy can improve the immunogenicity of cancer cells through the reactivation and subsequent innate sensing of immunogenic nucleic acid structures formed by transposable element (TE) sequences, a phenomenon called viral mimicry. However, the potential of viral mimicry to improve cancer vaccination remains unexplored. Here we show that the DNA methyltransferase inhibitor azacitidine induces a state of viral mimicry in mouse tumors, where TE induction leads to the upregulation of type I interferon responses and antigen presentation. This immunogenic state, mediated by the intracellular MAVS and STING sensing pathways, is required for the reprogramming of the immunosuppressive microenvironment and the expansion of vaccine antigen-specific T cells in the tumor. Combining viral mimicry treatment with therapeutic vaccination significantly improved tumor control and survival. Altogether our findings establish targeting the viral mimicry response as an effective strategy to license therapeutic cancer vaccination.

## Introduction

The clinical development of therapeutic cancer vaccines has lagged behind that of other immunotherapies such as checkpoint inhibitors or chimeric antigen receptor (CAR) T cells, and failure to translate promising preclinical data in patients has severely limited the use of cancer vaccines as therapeutic options across clinical indications^1,2^. The advent of mRNA-based vaccines holds considerable opportunities for this field, but despite recent work highlighting impressive long-term recurrence-free patient survival in responders, many trials also highlight the need to overcome remaining barriers to cancer vaccine efficacy to improve response rates^1,3–6^. Namely, poor T cell infiltration^5,7,8^ and low antigen presentation^9^ prevent effective T cell-antigen interactions, and immunosuppressive microenvironments^10^ and inhibitory signals can further promote T cell dysfunction in tumors^11,12^.

Epigenetic therapies, originally developed to reactivate silenced tumor suppressor genes, have emerged as potent modulators of tumor immunity, with the ability to upregulate antigen presentation^13–16^ and activate type I interferon (IFN-I) responses in cancer cells^17–20^. A key mechanism driving these immunomodulatory effects is the activation of transposable elements (TEs) within cancer cells, including ancient virus-derived elements, which are part of the broader TE repertoire that collectively comprises nearly half of the human genome^17–19^. DNA methyltransferase inhibitors (DNMTis) induce hypomethylation of TEs, which in turn promotes their transcription. TE transcription can lead to accumulation of immunogenic nucleic acid species in cancer cells, with the repetitive nature of TE sequences promoting formation of double-stranded RNA (dsRNA)^17,21,22^ and the reverse transcriptase (RT) enzymes used in the ‘copy-paste’ mechanism that TEs rely on for transposition across the genome generating RNA:DNA hybrids and cytosolic DNA^23,24^. These nucleic acid structures can activate intracellular sensors such as the receptors of the mitochondrial antiviral-signaling protein (MAVS) and stimulator of interferon genes (STING) pathways, triggering an IFN-I response, a process termed “viral mimicry”^17–19^. Despite the immunostimulatory properties, epigenetic therapies have shown limited efficacy as monotherapies in solid tumors^25^.

The ability of epigenetic therapies to induce viral mimicry, activate IFN-I signaling, and enhance antigen presentation in cancer cells provides a rationale for combining them with cancer vaccination. Preclinical studies suggest a potential for combining epigenetic treatment with vaccination^26–30^, but the mechanisms driving their efficacy, including the role of TE expression and viral mimicry, remain incompletely understood.

In this study, we assess a combination therapy approach integrating DNMTi treatment with mRNA lipid nanoparticle (LNP) vaccination targeting defined tumor associated and mutation-derived antigens in mouse solid tumors. We characterize the cancer-intrinsic response to DNMTi treatment, identifying induction of IFN-I signaling and increased antigen presentation that are dependent on the MAVS and STING viral mimicry signaling pathways. The induction of a viral mimicry state increases antigen presentation in cancer cells, limits the accumulation of immunosuppressive myeloid cells and promotes expansion of activated T cells in the tumor. DNMT inhibition improves control of tumors by otherwise ineffective therapeutic vaccines, establishing cancer cell-intrinsic viral mimicry as a critical mechanism that licenses cancer vaccination efficacy.

## Results

### Azacitidine increases cancer cell immunogenicity through IFN-I signaling

To investigate the potential of viral mimicry to improve cancer vaccine efficacy, we first sought to establish a preclinical cancer model in which epigenetic therapy enhances cancer cell-intrinsic immunogenicity. We performed RNA sequencing (RNAseq) to examine the immunomodulatory responses to a low dose of FDA-approved DNA methyltransferase (DNMT) inhibitor azacitidine (Aza) in B16F10 murine melanoma cells (Figure S1A). Consistent with previous studies^17,19^, pathway analysis revealed IFN-α response as the most highly enriched pathway in Aza-treated cells compared to untreated (UT) controls (Figure 1A, Figure S1B), which we confirmed by RT-qPCR analysis of a panel of interferon-stimulated genes (ISGs) and by flow cytometry analysis of ISG-encoded surface protein BST2^31^ (Figure 1B-C, Figure S1C-D). Notably, this response was cancer-specific, as Aza treatment induced ISG expression in B16F10 cells but not in the non-tumorigenic mouse melanocyte cell line Melan-A^32^, though both cell types responded to IFNβ control treatment (Figure S1E). Aza treatment further enhanced antigen presentation, as evidenced by dose-dependent increases in MHC surface expression (Figure 1D, Figure S1F). Beyond MHC proteins, Aza significantly increased expression of key genes involved in antigen processing and peptide loading prior to presentation (Figure 1E). This cancer-cell intrinsic response to Aza was also observed *in vivo*, where CD45- cells isolated from B16F10 tumors of Aza-treated mice showed increased expression of ISGs and antigen-presentation genes, together with elevated BST2 protein expression. (Figure 1F-J, Figure S1G).

**Figure 1.**
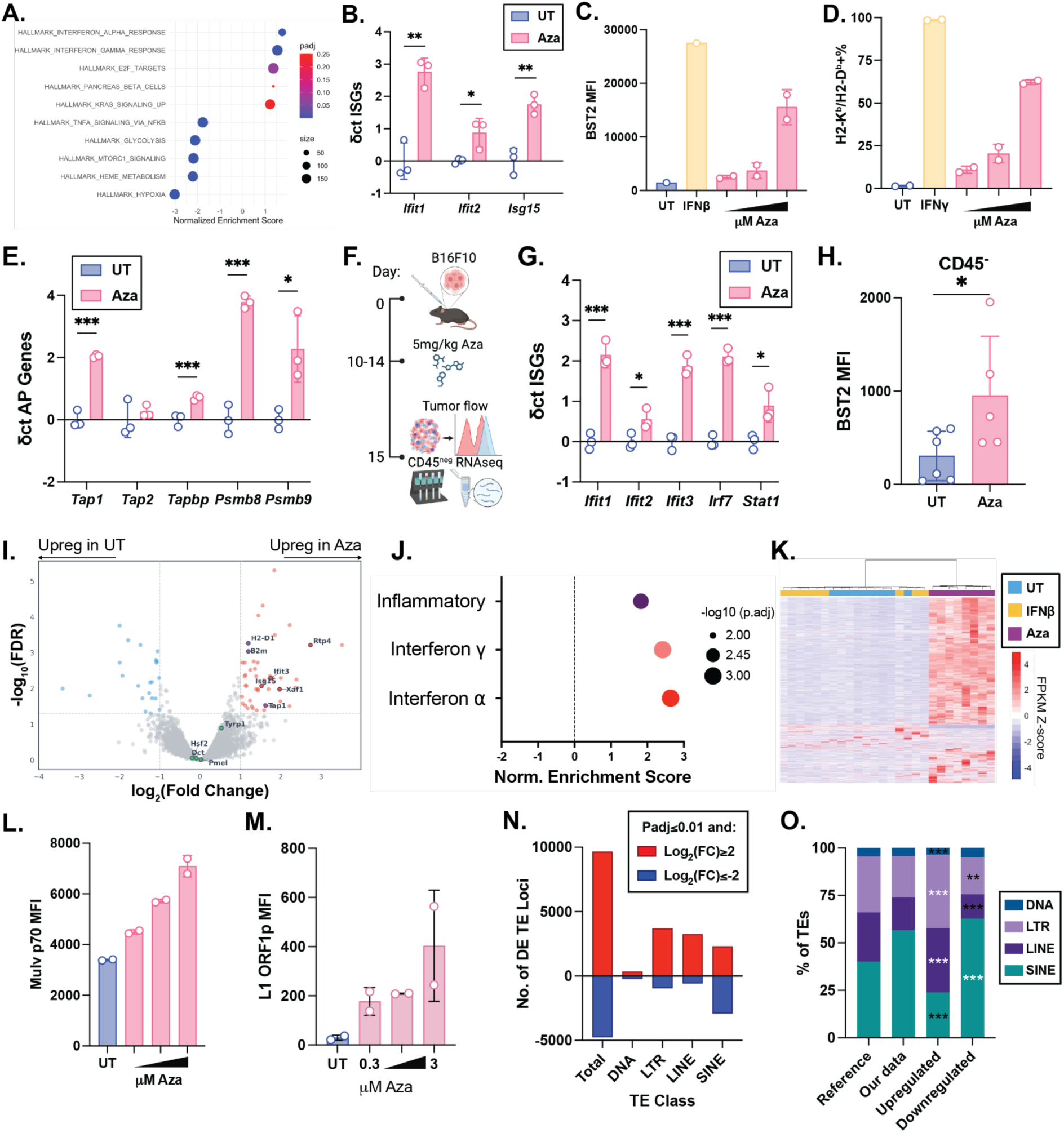
Azacitidine induces a viral mimicry state in B16F10 murine melanoma. **(A)** Pathway enrichment of Hallmark gene sets in total RNA sequencing from Azacitidine (Aza)-treated versus untreated (UT) B16F10 cells. **(B)** RNA expression (relative to *Hprt* housekeeping gene and UT control) of interferon stimulated genes (ISGs) four days post-Aza treatment in B16F10 cells, measured by reverse transcriptase quantitative polymerase chain reaction (RT-qPCR). **(C)** Expression of ISG-encoded BST2 protein following Aza dose escalation (0.3-10uM) treatment of B16F10 cells, measured by flow cytometry. **(D)** Presentation of H2-K^b^ and H2-D^b^ MHC alleles on B16F10 cells following dose escalation (0.3-10uM, 3-fold increases) Aza treatment. **(E)** Relative (normalized to *Hprt* and UT gene expression) expression of genes involved in antigen processing and presentation in Aza-treated B16F10 cells. **(F)** Schematic of *in vivo* Aza treatment regimen and downstream analysis of B16F10 tumors. **(G)** ISG RNA expression of pooled Aza-treated B16F10 tumors, normalized to *Hprt* housekeeping gene and pooled control (UT) tumors, by RT-qPCR. **(H)** ISG-encoded BST2 protein expression on non-immune (CD45^-^) tumor cells from Aza-treated and control (UT) mice. **(I)** Differentially expressed genes in non-immune tumor cells from Aza-treated and UT tumor-bearing mice with B16F10 tumor antigens and significantly differentially expressed ISGs, and genes from the antigen presentation pathway highlighted. **(J)** Gene set enrichment analysis of non-immune tumor cells from Aza-treated tumor-bearing mice. **(K)** Normalized expression (z-score of Fragments Per Kilobase Million; FPKM) of 5,000 most variable transposable elements (TEs) across samples based on coefficient of variation, with samples grouped by unbiased clustering. **(L)** Intracellular expression of the murine leukemia virus (MuLV)-encoded envelope protein (p70) in B16F10 cells upon a dose-escalating Aza treatment of B16F10 cells, by flow cytometry. **(M)** LINE1 ORF1 protein expression measured by Mean Fluorescence Intensity (MFI) following 5-day Aza treatment. **(N)** Number of significantly (Adjusted p-value; Padj<0.01) up (Log_2_(FoldChange); Log_2_(FC)>2) and down (Log_2_(FC)<-2)-regulated TEs in Aza-treated B16F10 cells, compared to UT controls, measured by RNA sequencing. Total represents the sum of differentially expressed loci across DNA, Long Terminal Repeat (LTR), Long Interspersed Nuclear Element (LINE), and Short Interspersed Nuclear Element (SINE) TE classes. **(O)** Class distribution of TEs across the mouse reference genome, TE loci expressed in B16F10 cells (expressed in >2/26 RNA sequencing samples, with >10 total counts across all samples), and TEs significantly up- or down-regulated in Aza-treated B16F10 cells (described in N). Across all panels, data represent mean +/- standard deviation. **(B-E)** are representative of at least two independent experiments. **(G)** N=3 technical replicates of tumor samples pooled across 5-6 mice per group. **(H)** N=5-6 mice per group, collected across two independent experiments. **(B), (E), (G),** and **(H)** were analyzed with unpaired T-tests and **(M)** was analyzed with hypergeometrical test. P values are shown; * p < 0.05, ** p < 0.01, *** p < 0.001, **** p < 0.0001.

**Figure S1.**
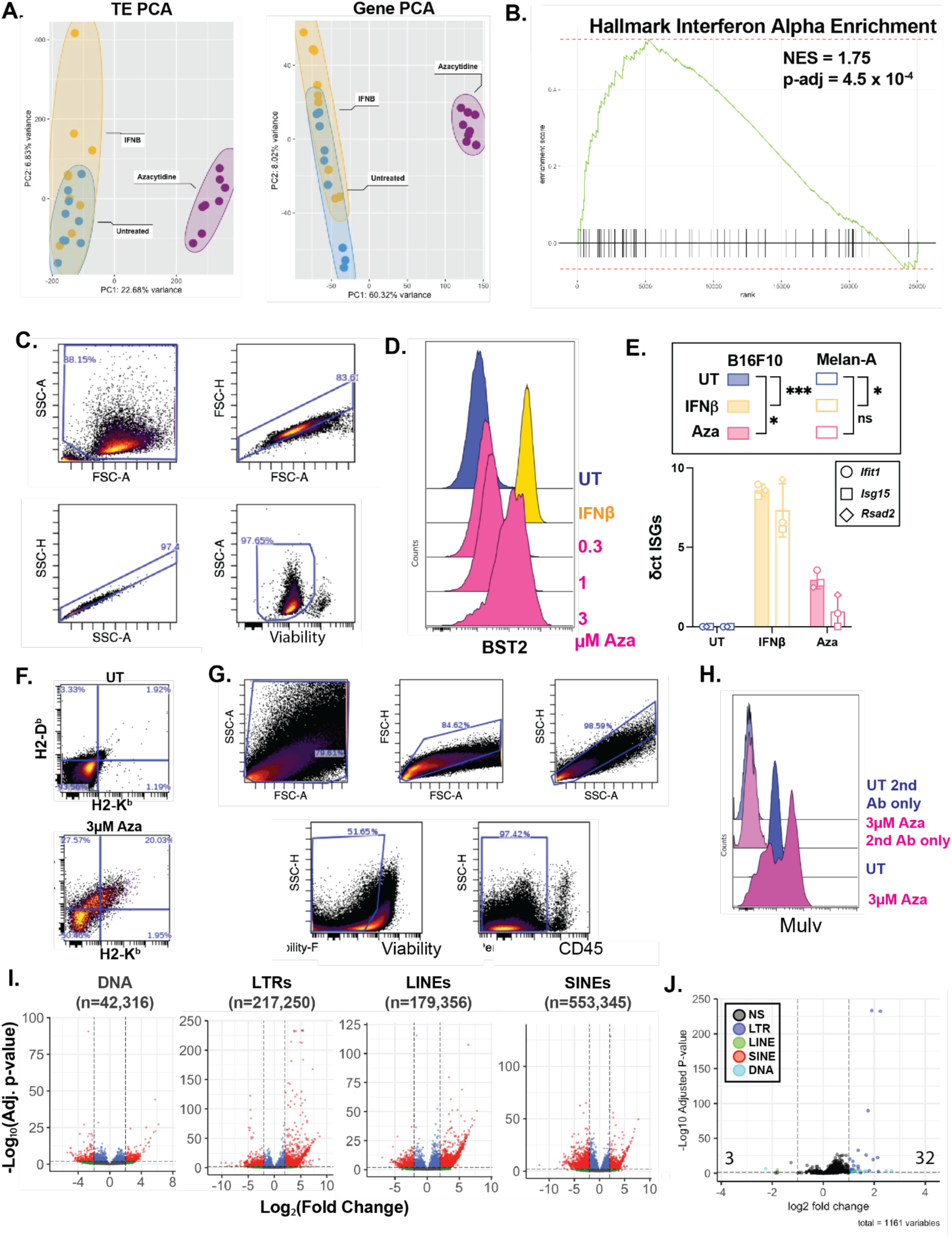
Azacitidine treatment confers a distinct transcriptomic signature to B16F10 murine melanoma cells. **(A)** Principal component analysis of total RNA sequencing from control (UT), interferon-beta (IFNβ), and Aza (300nM, 4 days)-treated B16F10 cells using total TE (left) or gene (right) expression. **(B)** Enrichment (quantified by normalized enrichment score; NES) of Hallmark Interferon Alpha pathway by gene set enrichment analysis (GSEA) in Aza-treated B16F10 cells compared to control (UT). **(C)** Flow cytometry gating strategy showing selection of morphologically normal, single, live B16F10 cells and **(D)** representative BST2 expression histograms corresponding to samples in Figure 1C. **(E)** ISG expression (relative to *Hprt* expression per sample and normalized to UT controls in each cell type) in B16F10 melanoma or Melan-A healthy melanocyte control, IFNβ-treated, and Aza-treated cells, measured by RT-qPCR. **(F)** MHC presentation on representative control (UT; left) and Aza-treated (right) B16F10 cells by flow cytometry. **(G)** Flow cytometry gating strategy for Figure 1H, showing selection of morphologically normal, single, live, CD45- cells from dissociated tumors. **(H)** Representative histograms of murine leukemia virus (MuLV) expression in UT and Aza-treated B16F10 cells, with secondary antibody-only background. **(I)** Total differential expression of TE loci in Aza-treated B16F10 cells compared to control (UT), by TE class (N= no. of TE loci analyzed per class, Adj. p-value<0.01 and Log_2_(fold change)>|2|). **(J)** Differential expression of TE subfamilies by RNA sequencing (Log2(fold change)>|1| and Adjusted p-value<0.01) in Aza-treated versus UT samples, colored by TE class. **(E)** was analyzed with paired T-test between shared genes across different samples. P values are shown; * p < 0.05, ** p < 0.01, *** p < 0.001, **** p < 0.0001.

Since induction of IFN-I responses following Aza treatment has previously been shown to be mediated by TE transcription^17,19^, we profiled TE expression using RNAseq. This revealed widespread TE upregulation following Aza treatment of B16F10, across thousands of TE loci (Figure 1K, Figure S1A). Flow cytometry analysis of TE-encoded MuLV envelope protein and the LINE-1 open reading frame 1 protein (L1 ORF1p) confirmed TE upregulation upon Aza treatment, increasing expression in a dose-dependent manner (Figure 1L-M, Figure S1H). Differential expression analysis identified 9,658 significantly upregulated TE loci, (Figure 1N, Figure S1I), over 30 upregulated subfamilies (Figure S1J). Class-specific analysis revealed that Aza significantly upregulated TEs belonging to the long terminal repeat (LTR) and long interspersed nuclear element (LINE) classes (Figure 1O).

These results demonstrate that Aza treatment induces a cancer cell-specific IFN-I response, enhances antigen presentation, and activates TE expression in B16F10 melanoma, validating its use to investigate epigenetic therapy’s impact on cancer vaccination.

### Viral mimicry signaling mediates immunomodulatory responses to Aza treatment

To investigate the role of viral mimicry in response to Aza, we generated B16F10 cells lacking Mitochondrial Antiviral Signaling (MAVS) or Stimulatory of Interferon Genes (STING) viral sensing pathways, alongside control (CTL) knockouts (Figure S2A).

Analysis of ISG expression by RT-qPCR revealed that the Aza-induced IFN-I response was significantly dependent on both MAVS and STING pathways (Figure 2A). To validate this response, we identified by RNAseq a core set of 27 ISGs significantly upregulated in B16F10 cells after treatment with IFNβ and found their upregulation following Aza treatment was markedly reduced in both MAVS^-/-^ and STING^-/-^ cells compared to CTL (Figure 2B, Figure S2B-C). We confirmed that the Aza-induced ISG response was mediated through the MAVS/STING–IFN-I axis, as it was lost in IFNAR-deficient cells and restored upon re-expression of MAVS or STING in the corresponding knockout cells (Figure S2D-E). Unbiased differential expression analysis of Aza-responsive genes across CTL, MAVS^-/-^ and STING^-/-^ cells revealed that ISGs and antigen-processing genes were among the responses most dependent on MAVS/STING signaling (Figure S2F-G). Consistent with this finding, Aza-induced MHC upregulation was significantly impaired in cells lacking viral mimicry signaling (Figure 2C, Figure S2H). Finally, aza treatment induced the release of several cytokines and chemokines by B16F10 cells *in vitro* (Figure S2I). Of note, release of CCL4 and CCL5, previously described as IFN-I-dependent^33,34^, was elevated upon Aza in CTL cells and absent in MAVS/STING^-/-^ cells (Figure S2J-K). Together, this demonstrates that the IFN-I and antigen presentation responses to Aza are dependent on MAVS and STING viral mimicry signaling pathways.

**Figure 2.**
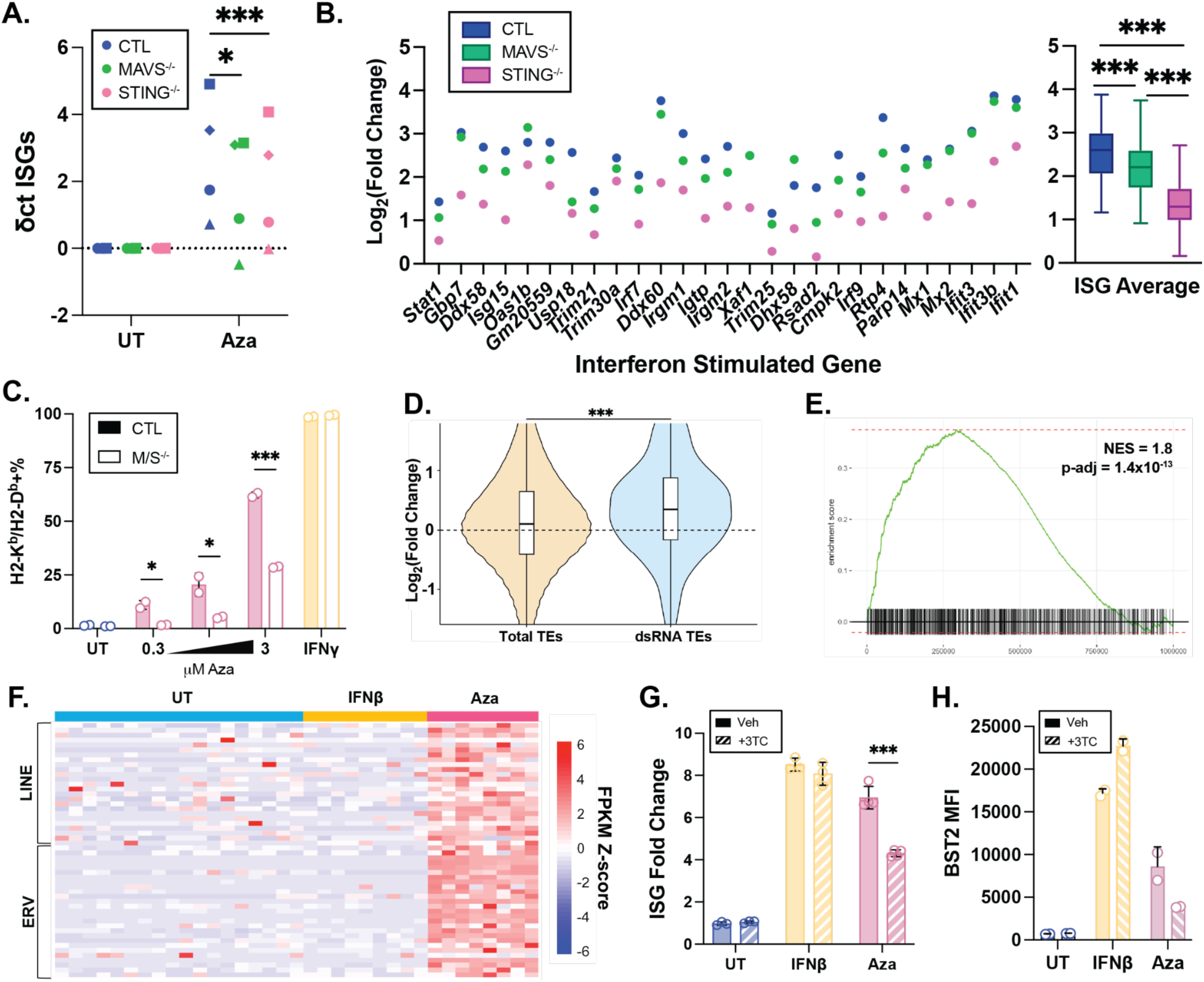
Type I interferon response and antigen presentation upregulation after Aza treatment are dependent on the MAVS and STING pathway and correlate with the upregulation of immunogenic TEs. **(A)** ISG expression (relative to *Hprt* housekeeping gene and UT controls) in Aza-treated B16F10 CTL, MAVS^-/-,^, and STING^-/-^ cells, measured by RT-qPCR. **(B)** Differential expression of individual gene (left) and average (right) B16F10 ISG signature between Aza-treated and UT CTL, MAVS^-/-^, and STING^-/-^ cells. **(C)** Frequency of MHC+ (H2-K^b^ or H2-D^b^) cells in B16F10 CTL and MAVS/STING^-/-^ (M/S^-/-^) cells following dose escalating Aza-treatment. **(D)** Differential expression of total expressed TE loci and TEs containing inverted-repeat sequences (dsRNA force>0.5; dsRNA TEs) following Aza treatment compared to control (UT). **(E)** Enrichment (quantified with normalized enrichment score; NES) of dsRNA TEs among total expressed TEs in Aza-treated samples. **(F)** Normalized expression (Fragments Per Kilobase Million z-score) of TEs containing open reading frames encoding functional reverse transcriptase enzymes, identified using gEVE^23,39^, with significant upregulation (Log2(fold change)>2 and Adjusted p-value<0.01) by Aza treatment. **(G)** ISG reporter activity of B16 Blue CTL cells treated with Aza with or without reverse transcriptase inhibitor Lamivudine (3TC), administered 12 hours pre-treatment and day 3 post-treatment. **(H)** ISG-encoded BST2 protein expression (Mean Fluorescence Intensity; MFI) in response to Aza treatment with or without Lamivudine (3TC). **(A)** and **(B)** were analyzed by paired T-test across matched genes from different samples. **(C)**, **(D)**, and **(G)** were analyzed by unpaired T-test. P values are shown; * p < 0.05, ** p < 0.01, *** p < 0.001, **** p < 0.0001.

**Figure S2.**
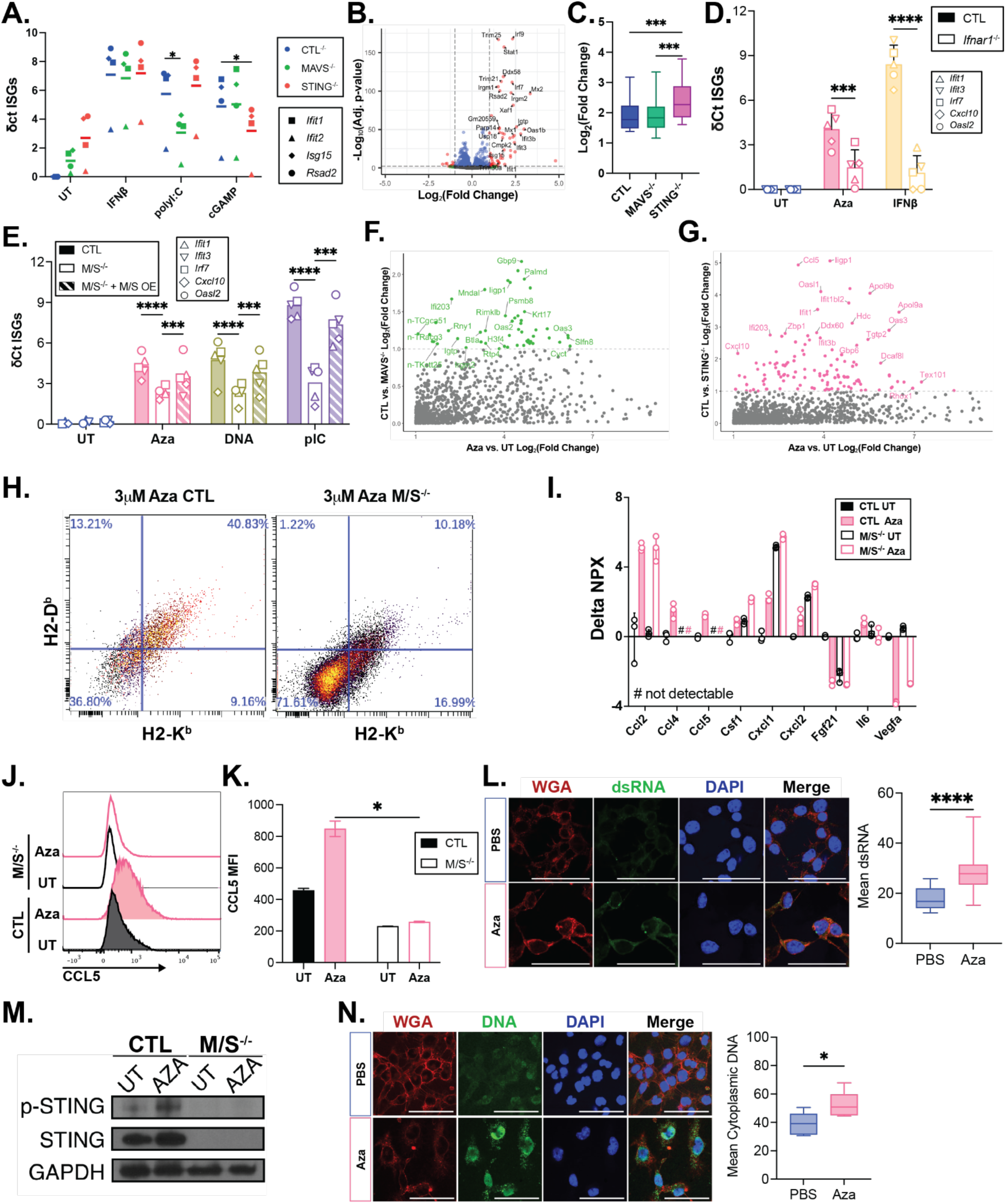
MAVS and STING shape the immunosimulatory response to aza in B16F10. All experiments are in B16F10 murine melanoma cells. **(A)** Expression of ISGs (relative to *Hprt* housekeeping gene and UT CTL) in CTL, MAVS^-/-^, and STING^-/-^ cells after treatment with IFNβ, MAVS pathway agonist polyI:C, or STING agonist cGAMP, measured by RT-qPCR. **(B)** Differential gene expression between IFNβ-treated and UT samples, with labeled genes indicating core B16F10-specific ISG signature (Genes with Log_2_(fold change)≥1 and Adjusted p-value≤0.05 in IFNβ-treated samples compared to UT across all genotypes). **(C)** Average expression of genes in core ISG signature following IFNβ treatment in CTL, MAVS^-/-^, and STING^-/-^ cells, analyzed with unpaired T-test. **(D)** ISG expression of *Ifnar1*^-/-^ B16F10 cells treated with 3µM Aza for three days or recombinant IFNβ (100 U/ml) for eight hours, measured with RT-qPCR, indicated with mean ± SD and analyzed with with two-way ANOVA multiple comparisons corrected with Holm-Šidák method. **(E)** ISG expression of M/S^-/-^ or MAVS/STING-rescued cells treated with 3µM Aza for three days or MAVS/STING agonists for eight hours, measured with RT-qPCR, indicated with mean and analyzed with two-way ANOVA multiple comparison corrected with Holm-Šidák method. **(F-G)** Differential gene expression of Aza-upregulated genes (Log2(fold change)≥1 and Adjusted p-value≤0.05 in CTL cells) in control cells (CTL; X-axis) compared to MAVS^-/-^ **(F)** or STING^-/-^ **(G)** in response to Aza treatment (Y-axis), with MAVS- and STING-dependent genes (Log2(fold change)≥1) highlighted in green and pink, respectively. **(H)** Presentation of MHC alleles H2-K^b^ and H2-D^b^ on Aza-treated CTL (left) and M/S^-/-^ (right) cells. **(I)** Normalized protein expression detected in the supernatant of B16F10 cells treated with Aza. **(J)** Histogram of CCL5 expression in CTL or M/S^-/-^ B16F10 cells treated with Aza. **(K)** Intracellular CCL5 expression in CTL or M/S^-/-^ B16F10 cells treated with Aza, indicated with mean ± SD and analyzed with two-way ANOVA multiple comparison corrected with Holm-Šidák method. **(L)** Representative images (left) and quantitation (right) of cytoplasmic dsRNA in B16F10 cells treated with Aza for 72 hours, using J2 antibody. Box plot indicates mean dsRNA intensity and was analyzed with unpaired T-test. **(M)** Western blot analysis of phosphorylated STING, total STING, and GAPDH in B16F10 CTL and M/S^-/-^ cells untreated or treated with Aza for four days. **(N)** Representative images (left) and quantitation (right) of cytoplasmic DNA using 35I9 antibody. Box plot indicates mean cytoplasmic DNA intensity in B16F10 cells treated with Aza for 72 hours and was analyzed with unpaired T-test. Wheat germ agglutin (WGA) was used to demarcate cell membranes. For quantitation of cytosolic DNA, cytosolic-specific ROIs were generated by subtracting the DAPI+ regions from the WGA+ regions. Scale bars denote 50 µm. P values are shown; * p < 0.05, ** p < 0.01, *** p < 0.001, **** p < 0.0001.

We next investigated mechanisms of viral mimicry pathway activation, focusing TE analyses on those predicted to form MAVS or STING ligands. TEs containing inverted repeat sequences can form double-stranded RNA (dsRNA) and activate a MAVS-mediated viral mimicry response^22^. Analysis of TEs containing sequences with inverted repeat regions, identified through a dsRNA force score^35,36^, revealed significantly increased expression of TEs capable of forming dsRNA compared to total TE loci (Figure 2D) and an enrichment analysis confirmed that Aza treatment preferentially upregulates dsRNA-forming TEs (Figure 2E). Accordingly, we quantified cytosolic dsRNA with immunofluorescence staining using J2 antibody and found that dsRNA species were increased upon Aza (Figure S2L). To examine the role of TEs in STING-mediated responses, we first confirmed STING pathway engagement upon aza treatment by measuring STING phosphorylation by Western Blot (Figure S2M). We then focused on open reading frames (ORFs)-containing TE and identified multiple TEs significantly upregulated in response to Aza treatment predicted to encode full-length reverse transcriptase (RT) enzymes (Figure 2F). RT activity can generate nucleic acid intermediates such as RNA:DNA hybrids and cytosolic DNA that activate the cGAS-STING pathway^23^. We performed immunofluorescence staining and observed a notable increase of cytoplasmic DNA content upon Aza (Figure S2N). Interestingly, when we treated B16F10 with the RT inhibitor Lamivudine (3TC), previously shown to retain activity against TE-encoded RTs^37,38^, we observed a reduced IFN-I response to Aza treatment, as measured by ISG reporter cells and BST2 flow cytometry (Figure 2G-H).

Collectively, these data indicate activation of a TE-mediated IFN-I viral mimicry response following Aza treatment and demonstrate that key immunostimulatory responses to epigenetic treatment are mediated by the viral mimicry sensing pathways MAVS and STING.

### Aza enables response to therapeutic cancer vaccination

To examine how the epigenetic treatment-induced viral mimicry response impacts therapeutic cancer vaccination, we generated a vaccine targeting Hsf2, a mutation-derived neoantigen we previously characterized in B16F10^40^, and the tumor associated antigens Tyrp1, Trp2, and gp100, using an mRNA-LNP pipeline established in our lab^41^ (Figure 3A). Aza pre-treated B16F10 cells showed significantly decreased growth when co-cultured with T cells from vaccinated mice (Figure 3B), suggesting Aza increased vaccine-induced T cell-mediated killing of cancer cells. Importantly, this translated to improved tumor control *in vivo*, with mice treated with a combination of therapeutic vaccination followed by Aza treatment (Vax+Aza) showing significantly slower tumor growth and lower tumor size at endpoint compared to mice untreated or receiving each monotherapy (Figure 3C-D, Figure S3). Tumor control mediated by combination treatment further improved mouse survival (Figure 3E, Figure S3). Importantly, the therapeutic benefit of combining vaccination with Aza extended to the B16F10 lung metastatic disease model, where combination treatment improves survival following intravenous B16F10 tumor challenge (Figure 3F).

**Figure 3.**
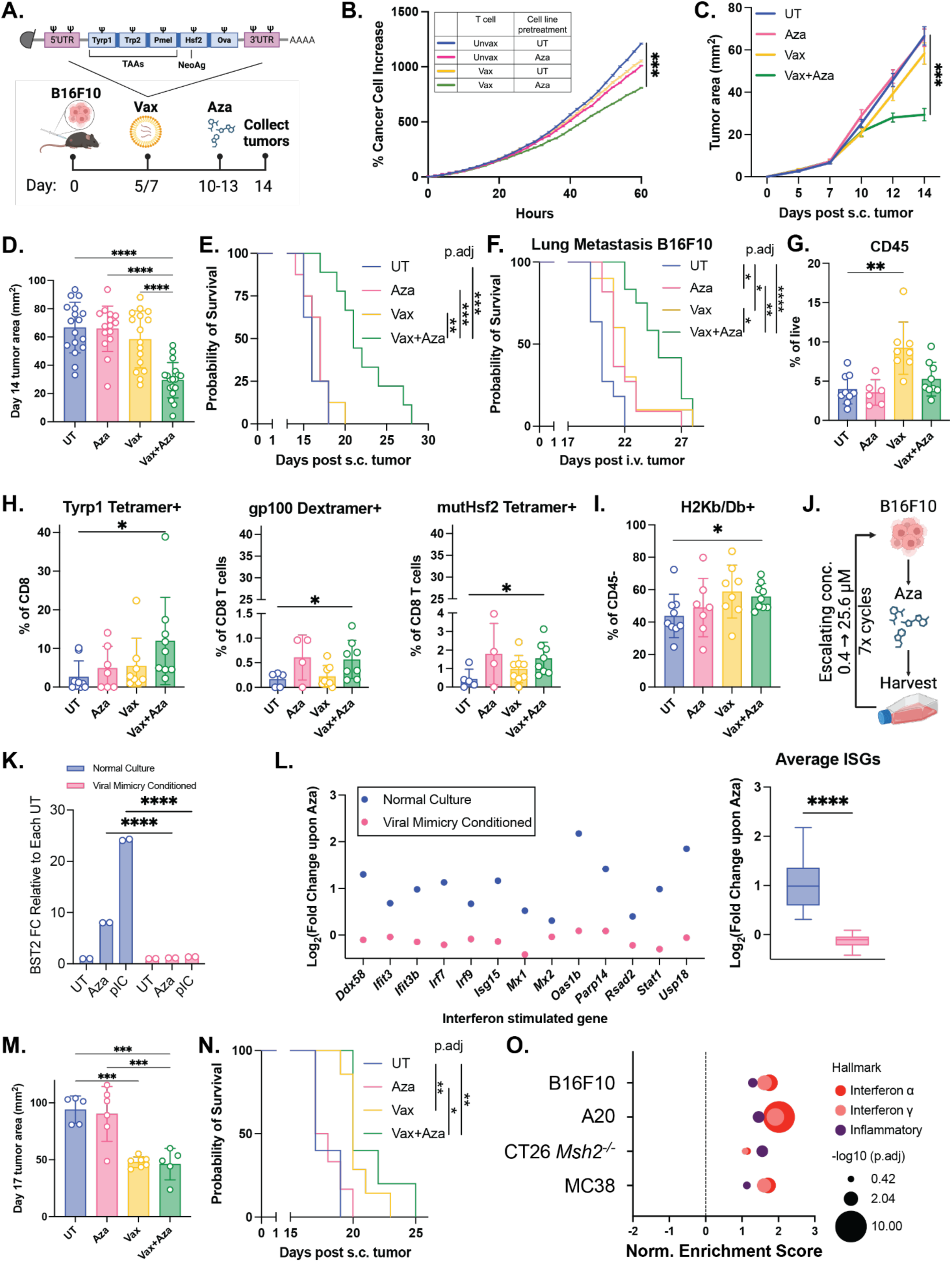
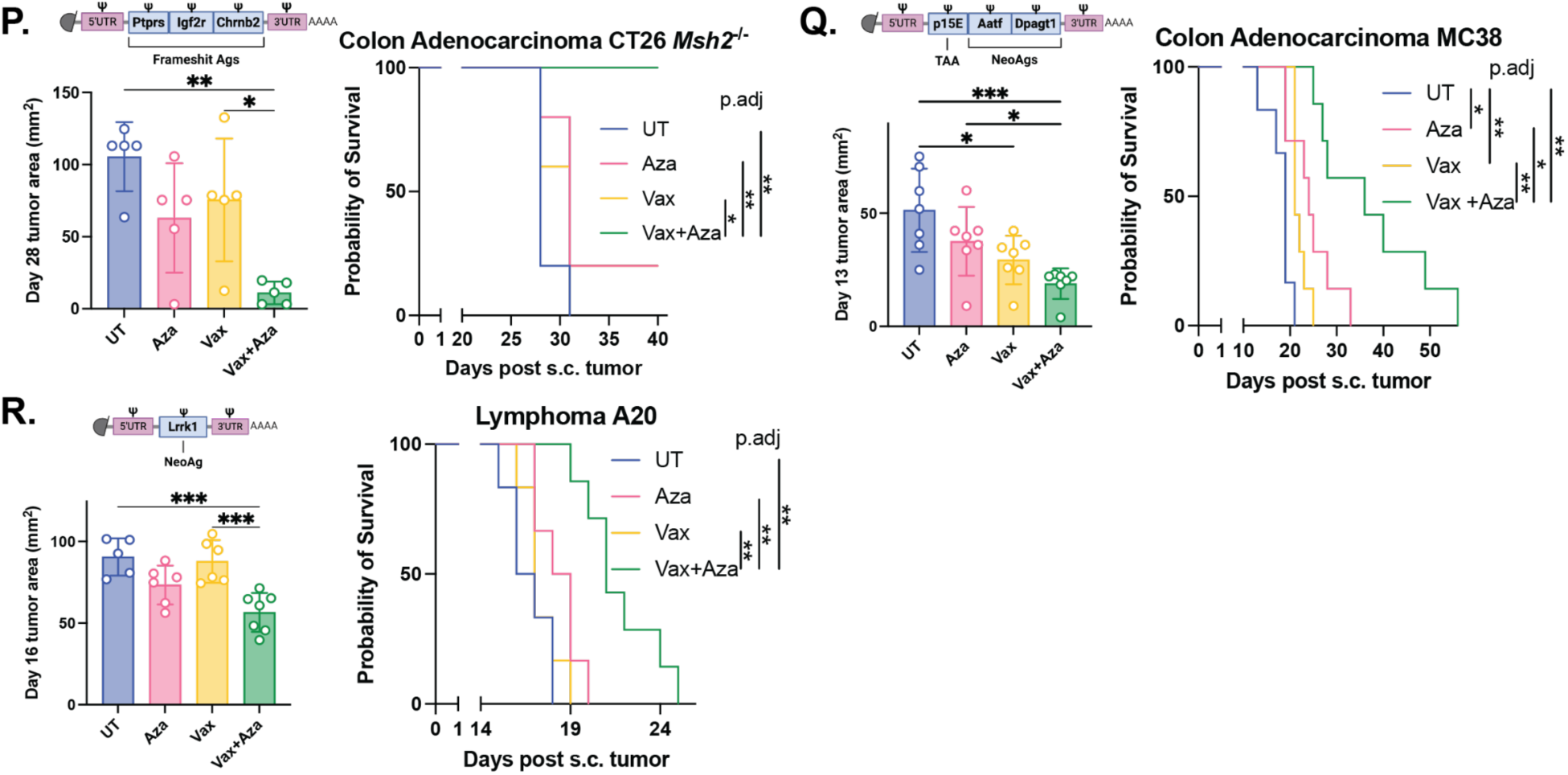
Aza enhances therapeutic cancer vaccine efficacy across tumor models. **(A)** Composition schematic (top) of B16F10-targeting messenger RNA lipid nanoparticle (mRNA LNP) vaccine containing 25-mer peptide sequences of tumor-associated antigens (TAAs) Tyrp1, Trp2, and gp100, and the B16F10 neoantigen Hsf2. Treatment schematic (bottom) showing combination epigenetic-vaccine (epi-vax) therapy regimen with prime-boost vaccination (5μg retro-orbital doses) and daily Aza (5mg/kg intraperitoneal) administration. **(B)** B16F10 cell growth kinetics (percentage growth from start of culture) during co-culture with T cells isolated from unvaccinated or mRNA LNP-vaccinated mice (prime-boost, two 5μg doses), with or without Aza pre-treatment (300nM, 72 hours), measured by red fluorescence protein reporter expression using Incucyte imaging platform. **(C)** Tumor growth of B16F10 tumor-bearing mice untreated or treated with Aza, Vax, or Vax+Aza. **(D)** Tumor size on day 14 of tumor-bearing mice under different treatments. **(E)** Survival curves of B16F10 tumor-bearing mice under treatments, with endpoint criteria of tumor area>100mm2 or reduced body score humane endpoint. **(F)** Survival curves of B16F10 lung metastasis-bearing mice untreated or treated with Aza, Vax, or Vax+Aza. **(G)** Frequency of total immune (CD45+) infiltrate of live cells, **(H)** Tyrp1, gp100, or Hsf2 antigen-specific (tetramer/dextramer+) cells of CD8 T cells, and **(I)** MHC+ (H2-K^b^+/H2-D^b^+) cells of non-immune (CD45-) cells in tumors at day 14 following treatment. Trp2 antigen-specific T cells were undetectable. **(J)** Schematic of viral mimicry-conditioned cell line generation. **(K)** BST2 expression fold change on the cell surface following Aza treatment for 72 hours. **(L)** ISG expression of normal culture B16F10 cells or viral mimicry-conditioned cells treated with Aza for 72 hours. The left panel presents individual ISG fold change, and the right panel box plot shows average ISG fold change upon Aza. **(M)** Tumor area and **(N)** survival of mice inoculated with viral-mimicry-conditioned B16F10 cells untreated or treated with Aza, Vax, or Vax+Aza. **(O)** Gene set enrichment analysis showing enrichment of interferon-α, interferon-γ, and inflammatory response signatures following azacytidine treatment in B16F10, A20, CT26 *Msh2*^−/−^, and MC38 cell lines. Dot color indicates the enriched hallmark pathway, and dot size indicates adjusted p value. **(P-R)** Tumor area and survival in mice bearing **(P)** CT26 *Msh2*^−/−^ colon adenocarcinoma, **(Q)** MC38 colon adenocarcinoma, **(R)** A20 lymphoma treated with Aza, Vax, or Vax+Aza. Bar plots are indicated with mean ± SD. Antigens targeted by each customized mRNA LNP are shown. **(B-C)** were analyzed with repeated-measures analysis of variance ANOVA. **(G-I)** and **(L)** were analyzed with unpaired T-test. **(K)** was analyzed with two-way ANOVA multiple comparisons corrected with Holm-Šidák method. Bar plots in **(D)**, **(M)**, **(P-R)** were analyzed with one-way ANOVA multiple comparisons corrected with Holm-Šidák method. Survival curves were analyzed with Log-rank test corrected with Holm-Šidák method. P values are shown; * p < 0.05, ** p < 0.01, *** p < 0.001, **** p < 0.0001.

**Figure S3.**
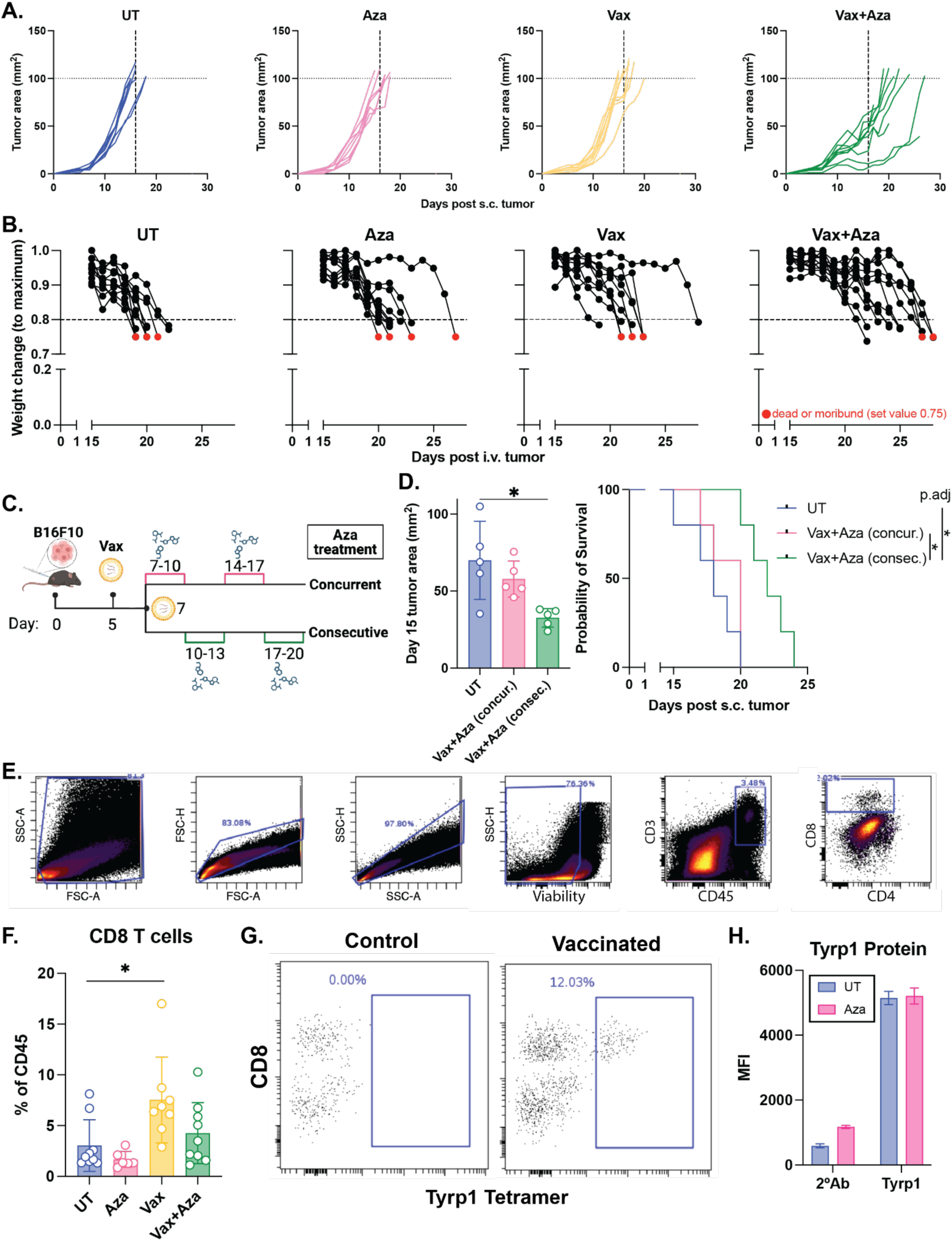
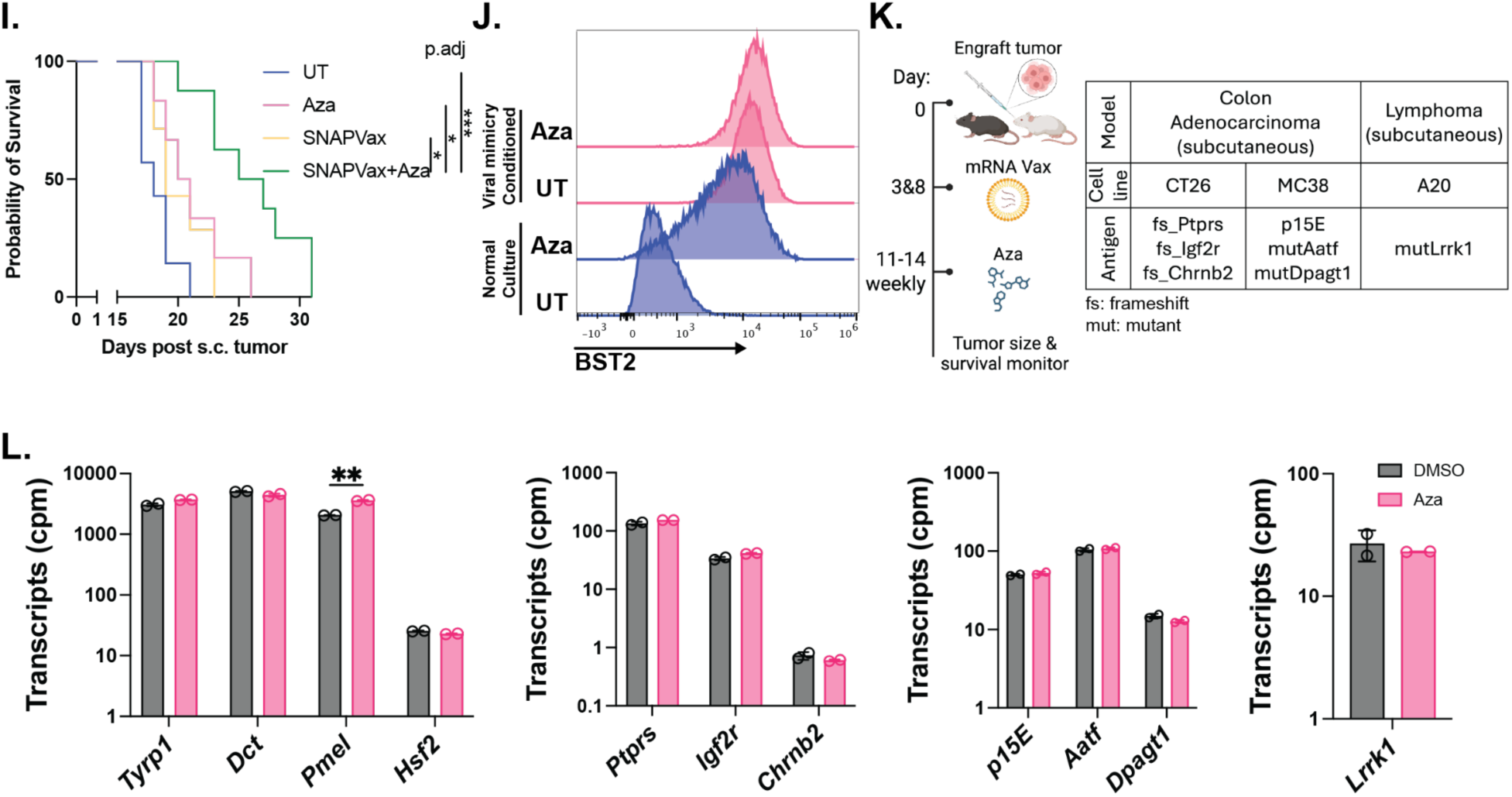
Therapeutic benefit of Aza-vaccine combination is schedule-dependent, and Aza preserves vaccine target antigen expression. **(A)** Individual tumor growth trajectories of B16F10 tumor-bearing mice untreated or treated with Aza, Vax, or Vax+Aza. **(B)** Individual body-weight curves of mice in the metastatic B16F10 lung model treated with Aza, Vax, or Vax+Aza. **(C)** Schematic of the two Aza treatment schedules for concurrent and consecutive regimens following vaccination. **(D)** Tumor area and survival curves in mice treated with concurrent versus consecutive Aza protocol following vaccination. Bar plot indicates mean ± SD, analyzed with one-way ANOVA multiple comparisons corrected with Holm-Šidák method. **(E)** Flow cytometry gating strategy for identification of CD8 T cells used for tetramer analysis in Figure 3. **(F)** CD8 T cell frequency (CD45+, CD3+, CD8+, CD4- cells) among total immune cells on day 14 post tumor engraftment, indicated with mean ± SD and analyzed with unpaired T-test. **(G)** Representative flow cytometry plots of Tyrp1 tetramer-positive T cell frequency (percent of total T cells) in unvaccinated (control) and vaccinated tumors. **(H)** Intracellular Tyrp1 protein expression in untreated and Aza-treated B16F10 cells measured by flow cytometry. **(I)** Survival curves of B16F10 tumor-bearing mice untreated or treated with Aza, SNAPVax, or SNAPVax+Aza. **(J)** Histogram of BST2 expression in viral mimicry-conditioned B16F10 cells treated with 3µM Aza for three days. **(K)** Schematic of treatment protocol for additional syngeneic C57BL/6 and Balb/c tumor models and table summarizing their corresponding previously identified antigens. **(L)** Target antigen expression across cell lines. From left to right: B16F10, CT26 *Msh2*^-/-^, MC38, and A20, indicated with mean ± SD and analyzed with multiple unpaired T-tests corrected with Holm-Šidák method. Survival curves were analyzed with Log-rank test corrected with Holm-Šidák method. P values are shown; * p < 0.05, ** p < 0.01, *** p < 0.001, **** p < 0.0001.

We next explored different Aza treatment schedules in combination with vaccine therapy and found that initiating Aza on the day of the vaccine booster abrogated its therapeutic benefit (Figure S3C-D), suggesting that the optimal therapeutic window for Aza occurs after vaccine-induced T cell priming has been established.

Using the original regimen, we collected tumors after aza treatment to assess the composition of the immune microenvironment by flow cytometry. This revealed a significant increase in total immune infiltrate following vaccination alone or after combination treatment, but not specifically of total CD8 T cell (Figure 3G, Figure S3E-F). However, only vaccination in combination with Aza treatment significantly increased expansion of T cells specific to vaccine-encoded antigens. This was the case of T cells specific to the tumor associated antigens Tyrp1 and gp100, and the neoantigen Hsf2, as measured by tetramer or dextramer staining, which further suggested a dominance of Tyrp1-specific T cells in our multi-antigen vaccine regimen, similar to what has been observed before^42^ (Figure 3H, Figure S3G). Since DNMT inhibitor treatment could differentially regulate expression of antigen-encoding transcripts, we controlled that the enhanced antigen-specific T cell expansion was not mediated by increased expression of the corresponding mRNA antigens *in vitro* and *in vivo* after azacytidine treatment (Figure 1I, S3H). Instead, we found a significant increase in surface MHC-I molecules on cancer cells *in vivo* in combination-treated tumors (Figure 3I).

We next asked whether the ability of Aza-induced viral mimicry to potentiate vaccine efficacy extended beyond mRNA-LNP vaccination. To test this, we used SNAPVax, a previously described peptide-based self-assembling nanoparticle vaccine that co-delivers antigenic peptides and TLR7 agonists to target mutant Hsf2 antigen^40^. Although vaccination with SNAPVax alone had limited therapeutic activity, its combination with Aza markedly delayed tumor progression and prolonged survival (Figure S3I), indicating that Aza-mediated viral mimicry can enhance antitumor T cell responses elicited by distinct vaccine platforms.

Chronic viral mimicry activation has been recently described as a state of cellular tolerance upon constitutive agonism of DNA- and RNA-sensors in cancer ultimately leading to reduced cellular immunogenicity^43^. To investigate how this state could impact response to epi-vax therapy, we established a model of chronic viral mimicry by conditioning B16F10 cells with an escalating dose of Aza (Figure 3J). By cycle 7, the conditioned cell line harbored high baseline ISG and ceased to respond to Aza treatment (Figure 3K-L, Figure S3J). To evaluate whether tumors with chronic viral mimicry are responsive or resistant to Vax+Aza, we engrafted viral mimicry-conditioned cells subcutaneously *in vivo*. Interestingly, tumors derived from viral mimicry-conditioned cells became responsive to vaccine monotherapy, contrary to control tumors, whereas additional azacytidine administration did not further improve tumor control (Figure 3M-N). These results suggest that tumors with pre-existing chronic viral mimicry may be intrinsically more permissive to vaccine-mediated anti-tumor immunity, limiting the added benefit of further viral mimicry induction by epigenetic therapy.

To determine whether the therapeutic benefit of combining Aza with cancer vaccination extends beyond B16F10 melanoma and lung metastasis, we evaluated this strategy across additional preclinical tumor models with defined vaccine-targetable antigens. These included the A20 BALB/c lymphoma model, targeting the mutation-derived neoantigen Lrrk1^44^; the CT26 *Msh2*^-/-^ BALB/c colon adenocarcinoma model, targeting the frameshift antigens Ptprs, Igf2r, and Chrnb2^45^; and the MC38 C57BL/6 colon adenocarcinoma model, targeting the tumor-associated antigen p15E and the neoantigens Aatf and Dpagt1^46^ (Figure S3K). We first performed bulk RNAseq following *in vitro* azacytidine treatment to assess whether azacytidine induced viral mimicry programs in these tumor cell lines and to determine whether Aza treatment altered expression of the selected vaccine antigens. Across models, azacytidine induced type I and type II interferon programs without affecting expression of the targeted antigens (Figure 3O, Figure S3L). We then generated mRNA vaccines encoding the relevant antigens for each model and evaluated the therapeutic activity of azacytidine, vaccination, or their combination i*n vivo*. Consistent with our findings in subcutaneous and metastatic B16F10 tumors, azacytidine or vaccination alone had limited therapeutic activity, whereas sequential administration of therapeutic vaccination followed by azacytidine significantly improved tumor control across all models (Figure 3P-R).

Together, these data suggest that the viral mimicry drug Aza synergizes with vaccine-induced anti-tumoral response and represents a broader strategy to potentiate antitumor vaccination.

### Viral mimicry signaling drives improved epi-vax therapeutic responses

Since viral mimicry sensing is central to the immunogenic response to epigenetic therapy in cancer cells, we sought to understand the contribution of viral mimicry towards epi-vax combination therapy efficacy.

We measured effector cytokine responses of ovalbumin (ova)-specific CD8 (OT-I) T cells upon *ex vivo* co-culture with Aza pre-treated B16F10 ova-expressing cells. We found that OT-I activation was significantly reduced when co-cultured with either MAVS^-/-^ or STING^-/-^ cells compared to CTL B16F10 cells, demonstrating that the increased recognition of Aza-treated cancer cells by T cells relies on the cancer cell-intrinsic viral mimicry response (Figure 4A, Figure S4A). This viral mimicry response was required for the efficacy of epi-vax treatment *in vivo*, as mice engrafted with dual MAVS/STING knockout (M/S^-/-^) B16F10 were not able to control tumor growth in response to combination therapy, contrary to what was observed in mice engrafted with CTL tumors (Figure 4B, Figure S4B). Importantly, no difference in growth of CTL and M/S^-/-^ cells was observed *in vitro,* or *in vivo* when treated with vehicle control or vaccination alone, confirming no intrinsic differences in tumor growth rates that could underlie differential responses to epi-vax treatment (Figure S4C-E).

**Figure 4.**
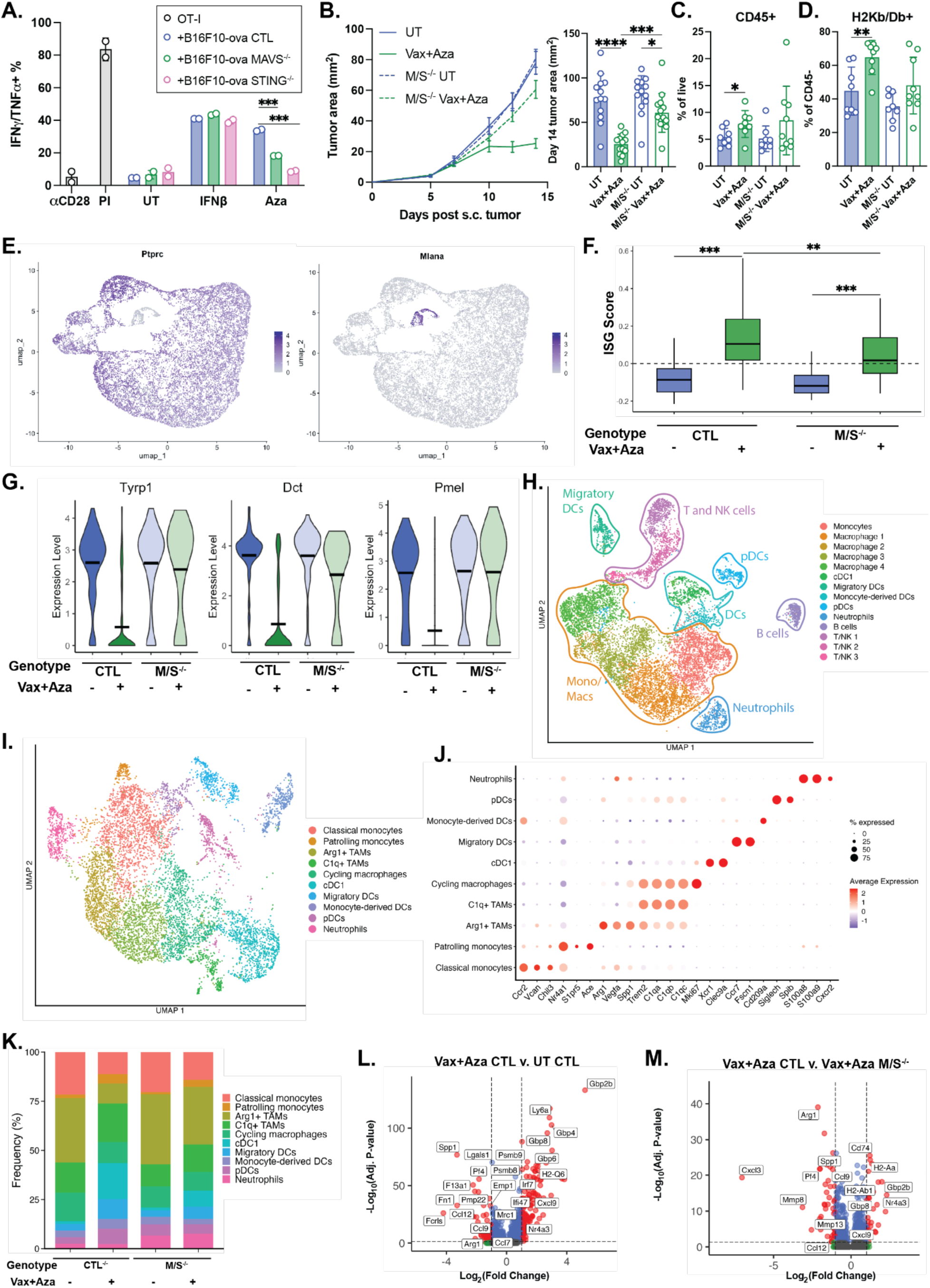
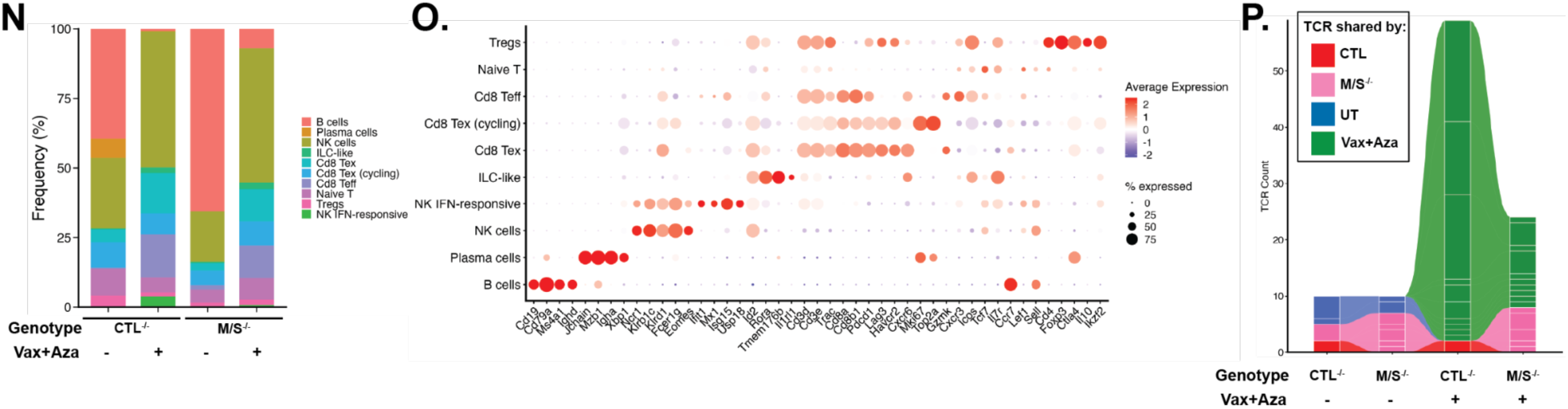
Cancer-cell viral mimicry is required for Aza-enhanced vaccine efficacy and remodeling of the tumor microenvironment. **(A)** Cytokine-producing (IFNγ/TNFα+) T cell frequency following co-culture of wild-type (C57Bl/6) or OT-I splenocytes with Aza pre-treated or control (UT) B16F10-Ova cells across CTL, MAVS^-/-^, and STING^-/-^ genotypes, indicated with mean ± SD and analyzed with unpaired T-test. **(B)** Tumor growth and tumor area on day 14 post tumor engraftment in mice bearing CTL or MAVS/STING^-/-^ (M/S^-/-^) tumors treated with epi-vax therapy, analyzed with one-way ANOVA multiple comparisons corrected with Holm-Šidák method. **(C)** Total immune cell (CD45+) frequency and **(D)** MHC-positive non-immune cell frequency in CTL and M/S^-/-^ tumors treated with epi-vax therapy, indicated with mean ± SD and analyzed with unpaired T-test. **(E)** Scaled expression of Ptprc (CD45; left) and Mlana (right) across all cells recovered in sequencing, following unbiased clustering on UMAP. **(F)** Scaled expression of an IFN-I response gene signature (ISG score) consisting of 27 ISGs identified through RNAseq (Figure S2B) in cancer cells across treatment groups, analyzed with two-sided Wilcoxon rank-sum test. **(G)** Normalized expression of *Tyrp1*, *Dct*, and *Pmel* encoding tumor associated antigens in cancer cells across treatment groups. **(H)** Unbiased re-clustering of tumor-infiltrating immune populations following removal of cancer cells. Myeloid and lymphoid populations labeled according to lineage-defining gene markers in Figure S4J. **(I)** Unbiased re-clustering of myeloid populations and the marker gene expression in **(J)**. **(K)** Relative frequency of tumor-infiltrating myeloid subpopulations across treatment groups. **(L)** Differential expression of genes in tumor-associated macrophage populations from CTL epi-vax treated tumors relative to UT controls and (**M**) Epi-vax treated CTL tumors compared to M/S^-/-^, with key significantly differentially expressed (Log2(Fold Change)>|1| and adj. p-value<0.01) phenotype and function-associated myeloid markers highlighted. **(N)** Relative frequency of tumor-infiltrating lymphoid subpopulations across treatment groups with their marker gene expression in **(O)**. **(P)** Absolute number of tumor-infiltrating T cells containing T cell receptors (beta chain) shared between tumors, across different treatment groups. P values are shown; * p < 0.05, ** p < 0.01, *** p < 0.001, **** p < 0.0001.

**Figure S4.**
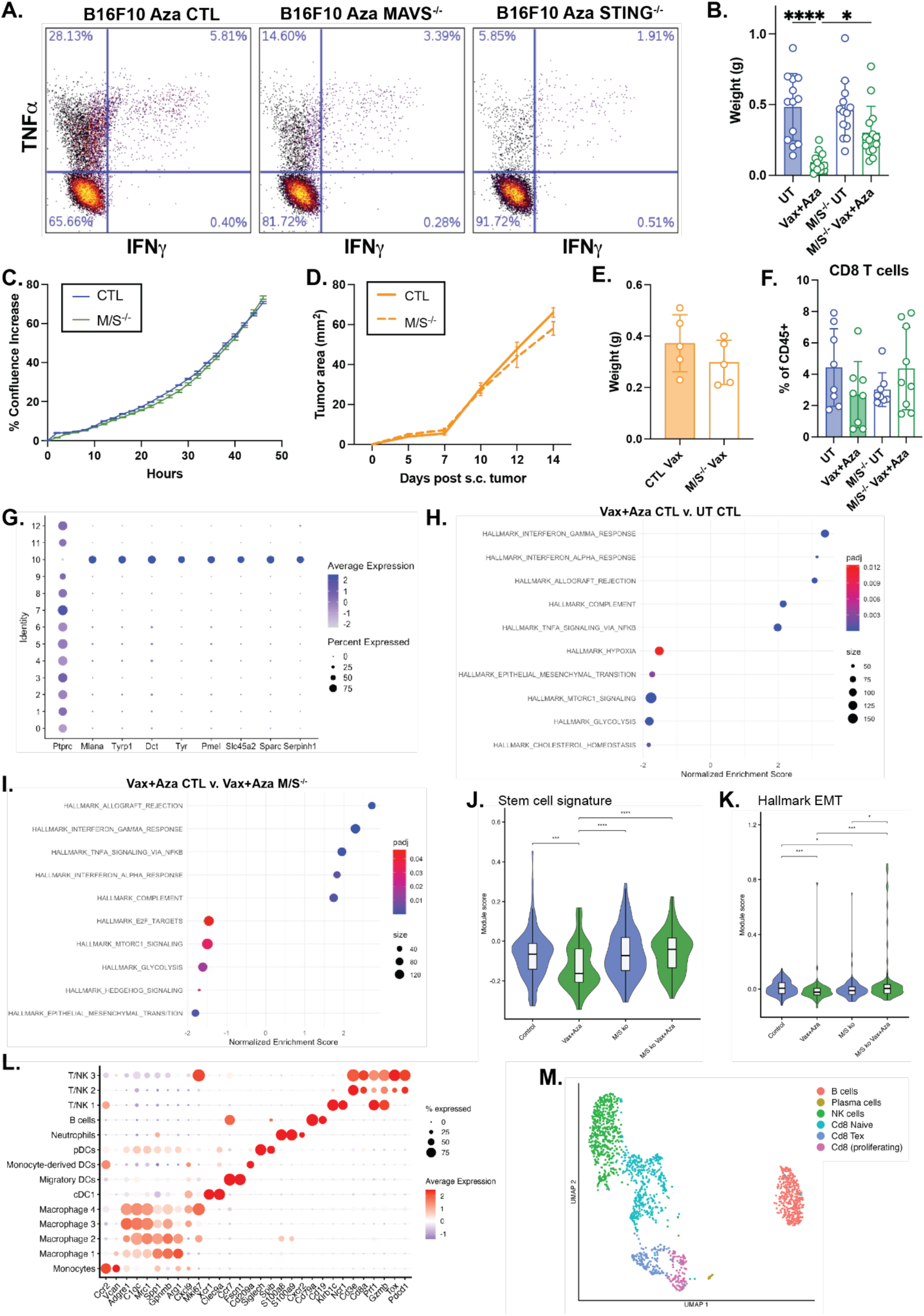
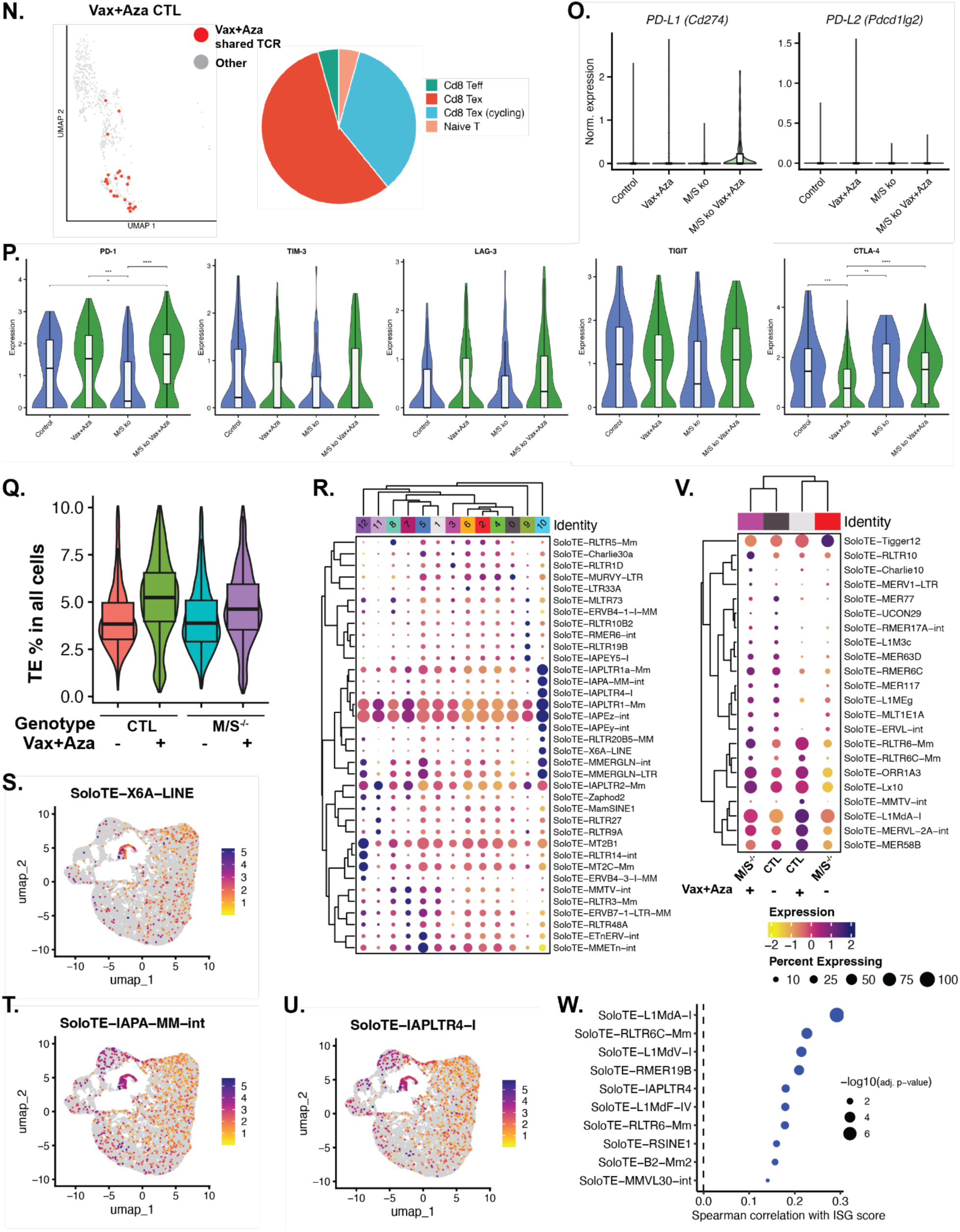
Single cell RNA sequencing identifies distinct tumor immune landscapes in epi-vax treated tumors dependent on cancer cell-intrinsic viral mimicry signaling. **(A)** Representative cytokine (IFNγ/TNFα) expression inova-reactive CD8 T cells following co-culture with Aza pre-treated B16F10 CTL, MAVS^-/-^, and STING^-/-^ cells. **(B)** Tumor weights on day 14 post engraftment in mice bearing CTL or MAVS/STING^-/-^ (M/S^-/-^) tumors treated with epi-vax therapy, indicated with mean ±SD and analyzed with one-way ANOVA multiple comparisons corrected with Holm-Šidák method. (C) *In vitro* growth over time (% increase in confluence) of B16F10 CTL versus M/S^-/-^ cells measured by Incucyte system. **(D)** Tumor growth in mice bearing CTL or M/S^-/-^ tumors treated with vaccine monotherapy. **(E)** Tumor weights on day 14 post engraftment from treatment groups in (D). **(F)** CD8 T cell frequency (CD45+, CD3+, CD8+, CD4-) in CTL and M/S^-/-^ tumors following epi-vax treatment. **(G)** Scaled relative expression of immune (*Ptprc*) and melanoma lineage markers across tumor infiltrating cell populations. **(H)** Pathway enrichment of hallmark gene sets in cancer cells from epi-vax treated CTL tumors compared to UT or **(I)** Epi-vax treated CTL tumors relative to M/S^-/-^. **(J)** Stem cell signature (*Nes, Kdm5b, Zfp42, Ctnnb1, Zscan4, Epas1, Ezh2, Hif1a, Myc, Notch1, Pou5f1, Bmi1, Sox2, Twist1, Nanog, Lgr5, Prom1, Klf4, Abcg2, Cd34,* and *Cd44*) and hallmark EMT **(K)** modular scores in cancer cells, analyzed with two-sided Wilcoxon rank-sum test. **(L)** Scaled expression of key immune lineage-defining genes, across tumor-infiltrating immune subpopulations. **(M)** UMAP representation of unbiased clustering of tumor-infiltrating lymphoid cells. **(N)** UMAP representation of tumor-infiltrating lymphoid cells in Epi-vax-treated CTL tumors, with cells containing T cell receptor beta sequences shared between epi-vax treated tumors highlighted in red, with pie chart indicating shared T cell subpopulation. **(O)** Canonical checkpoint molecule expression in cancer cells and in T cells **(P)**, analyzed with two-sided Wilcoxon rank-sum test. **(Q)** Mean percentage of TEs across all cells, stratified by treatment group**. (R)** Dotplot of sub-family level TE markers across all Seurat clusters. Cancer cells (cluster 10) showcase a marked increase in the expression of TE subfamilies, with UMAP projections of IAPA, IAPALTR4, X6A-LINE shown in **S-U. (V)** Dotplot of sub-family-level TE markers in only cancer cells, stratified by treatment group. **(W)** Spearman correlation identifies specific TE subfamilies whose expression in cancer cells correlate with ISG score. P values are shown; * p < 0.05, ** p < 0.01, *** p < 0.001, **** p < 0.0001.

Interestingly, while we detected an increase of total immune infiltrate in response to treatment for both CTL and M/S^-/-^, the difference was significant only in control tumors (Figure 4C, Figure S4F). Similarly, we found a significant increase in MHC presentation on cancer cells in response to combination treatment in control tumors but not in M/S^-/-^ tumors (Figure 4D).

### Epi-vax treatment causes effector T cell expansion and immunosuppressive myeloid depletion

To dissect the impact of epi-vax therapy on the tumor microenvironment and profile the contribution of cancer cell-intrinsic viral mimicry signaling towards this response, we performed single cell RNAseq (scRNAseq) on control or M/S^-/-^ tumors treated with epi-vax therapy, enriching for the immune compartment of tumors. An initial clustering revealed a small population of cells with no expression of CD45 (*Ptprc*) and high expression of melanocyte markers like *Mlana* and *Tyr,* identifying these as cancer cells (Figure 4E, Figure S4G). The cancer cells collected from epi-vax treated mice showed significant upregulation of ISGs compared to cells collected from untreated mice, and epi-vax M/S^-/-^ cancer cells showed significantly reduced ISG expression relative to CTL cancer cells (Figure 4F). We validated this result using gene set enrichment analysis, which highlighted interferon alpha and gamma signaling as the most enriched responses to epi-vax treatment (Figure S4H) and confirmed our previous observations from B16F10 cells treated *in vitro* (Figure 2). Additionally, the enrichment for interferon responses was also observed when comparing cancer cells from epi-vax-treated CTL to M/S^-/-^ tumors, showing that these effects are dependent on viral mimicry signaling *in vivo* (Figure S4I). Interestingly, we also observed a dramatic downregulation of *Tyrp1, Dct,* and *Pmel*, genes encoding B16F10 tumor associated antigens uniquely in epi-vax treated tumors with intact viral mimicry signaling (Figure 4G), but without increases in resistant stem cell programs or epithelial-to-mesenchymal transition programs (Figure S4J-K), suggesting antigen downregulation being the main immunoediting activity taking place in this group.

Upon re-clustering of the immune cell populations, we identified 14 major immune cell subsets (Figure 4H), including myeloid populations monocytes (*Ccr2* and *Vcan*), macrophages (*Adgre1*, *C1qc*, *Mrc1*, *Spp1*, *Gpnmb*, and *Arg1*), dendritic cells (DC) (*Xcr1*, *Clec9a*, *Ccr7*, *Fscn1*, *Cd209a*, *Siglech*, and *Spib*), and neutrophils (*S100a8* and *S100a9*) (Figure 4H, Figure S4L). These also include lymphoid populations, such as B cells (*Cd79a* and *CD19*) and T/NK cells (*Klrb1c*, *Nrc1*, *Cd3e*, *Cd8a*, *Prf1*, *Gzmb*, *Tox* and *Pdcd1*) (Figure 4H, Figure S4L).

Among myeloid cells, we found that epi-vax combination led to an enrichment of cDC1 in the TME, which was limited in M/S^-/-^ tumors unable to elicit viral mimicry. In addition, we observed a strong depletion of an immunosuppressive Arg1^+^ tumor associated macrophage population (Arg1+ TAMs; defined by high *e*xpression of *Arg1*, *Spp1*, *and Vegfa*; Figure 4I-K), A differential expression analysis across TME macrophages populations between epi-vax-treated and vehicle CTL tumors revealed significant upregulation of many ISGs and genes involved in antigen processing and presentation (Figure 4L). Conversely, genes associated with pro-tumoral immunosuppressive macrophage phenotypes, including angiogenesis and tissue remodeling programs, were significantly downregulated (Figure 4L). We observed similar differences in gene expression in TAMs when comparing epi-vax-treated CTL to epi-vax-treated M/S^-/-^ tumors (Figure 4M). Interestingly, we observed an enhanced expression of *Cxcl9* and decrease of *Spp1* in response to epi-vax treatment in CTL TAMs (Figure 4L), an effect that is dependent on cancer cell-intrinsic viral mimicry signaling (Figure 4M), aligning with previous reports identifying this ratio as a predictor of clinical outcomes across tumor types^47^. Altogether, this highlights the ability of viral mimicry signaling to polarize TME macrophage populations towards an antitumoral phenotype.

Analysis of lymphoid populations revealed conserved effects of epi-vax treatment across tumor genotypes, including expansion of NK cells and depletion of B cells (Figure 4N-O, Figure S4M). However, both effector and exhausted CD8 T cells, and an NK IFN-responsive population were markedly more enriched in epi-vax-treated tumors with intact viral mimicry signaling (Figure 4N-O). We further performed T cell receptor (TCR) sequencing analysis on Tumor infiltrating T cells, which allowed identification of TCRs shared across tumor samples. Strikingly, cells with TCRs shared between both CTL and M/S^-/-^ tumors treated with epi-vax, likely indicative of vaccine antigen specificity, were clonally expanded in CTL tumors compared to M/S^-/-^ (Figure 4P, Figure S4N) and adopted a proliferative or exhausted phenotype (Figure S4M-N). Because Aza has been reported to induce immune checkpoint expression^48^, we next asked whether their expression in tumor or T cells could reveal additional therapeutic vulnerabilities. However, we did not detect significant increases of intratumoral expression of canonical checkpoint molecules after epi-vax treatment (Figure S4O-P).

We further harnessed this scRNASeq dataset to quantify the dynamics of TE expression in tumors *in vivo*. We first confirmed that TE expression was broadly upregulated in tumors from animals which received Aza, whether they were engrafted with CTL or M/S^-/-^ cancer cells (Figure S4Q). Interestingly, we identified multiple TE subfamilies, mostly from the LTR family, that were specifically overexpressed in cancer cells (Figure S4R-U) and modulated by treatment *in vivo* (Figure S4V). Importantly, we identified specific TE subfamilies expressed in cancer cells and that were positively correlated with IFN-I responses *in vivo* (Figure S4W).

Altogether these results indicate that epi-vax therapy leads to a cancer intrinsic viral mimicry-dependent depletion of immunosuppressive myeloid program and expansion of NK cells and CD8 T cells, ultimately resulting in control of tumor growth and reduced tumor burden.

### Screening identifies potential novel viral mimicry drugs

Epi-vax therapy has the potential to effectively limit tumor growth and increase survival, and viral mimicry signaling is critical to its therapeutic efficacy. For this reason, we designed a screening platform to identify other drugs with the potential to activate viral mimicry responses in cancer cells. Using ISG reporter B16 Blue cells and comparing control CTL to MAVS^-/-^ and STING^-/-^ cells, we developed a high-throughput system to identify IFN-I responses to drugs that were dependent on intracellular nucleic acid sensing. Treatment with Aza yielded an IFN-I response in CTL cells that was significantly reduced in MAVS^-/-^ and STING^-/-^ cells, as we observed previously (Figure S5A). A comprehensive screen of 247 cancer drugs using this approach revealed 61 drugs that activate a cancer-intrinsic ISG response to treatment (Figure S5B, Supplemental Table 1). Of these, 45 drugs activated a MAVS or STING-dependent ISG response, indicating potential viral mimicry activity (Figure S5A). Among these, we found that the histone deacetylase inhibitor Entinostat (Ent) activated a robust STING-dependent IFN-I response. We further profiled its response in B16F10 by RNAseq. Pathway analysis of Ent-treated B16F10 cells revealed Interferon Alpha Signaling as the most highly enriched response upon treatment, mimicking the effect observed with Aza (Figure S5D, Figure S5E). TE differential expression analysis further indicated a large dysregulation of TE expression across classes and identified several TE subfamilies significantly upregulated (Figure S5F-H). The upregulation of TE loci prompted further investigation into the role of MAVS and STING signaling pathways towards the IFN-I response. We performed differential expression analysis of the B16F10 ISG signature and found a significantly STING-dependent ISG response to Ent treatment, which we validated using RT-qPCR (Figure S5I-J). We further found a significant upregulation of many genes involved in antigen processing and presentation following Ent treatment (Figure S5K-L), which we confirmed by measuring MHC-I protein expression at the surface Ent-treated cells. Importantly, the upregulation of MHC-I molecules at the surface of treated cells was dependent on MAVS/STING signaling (Figure S5M).

Together, this suggests that different therapies such as Entinostat also have the potential to activate TE upregulation, IFN-I signaling, and antigen presentation responses in B16F10 and therefore have the potential to improve the therapeutic cancer vaccination.

**Figure S5.**
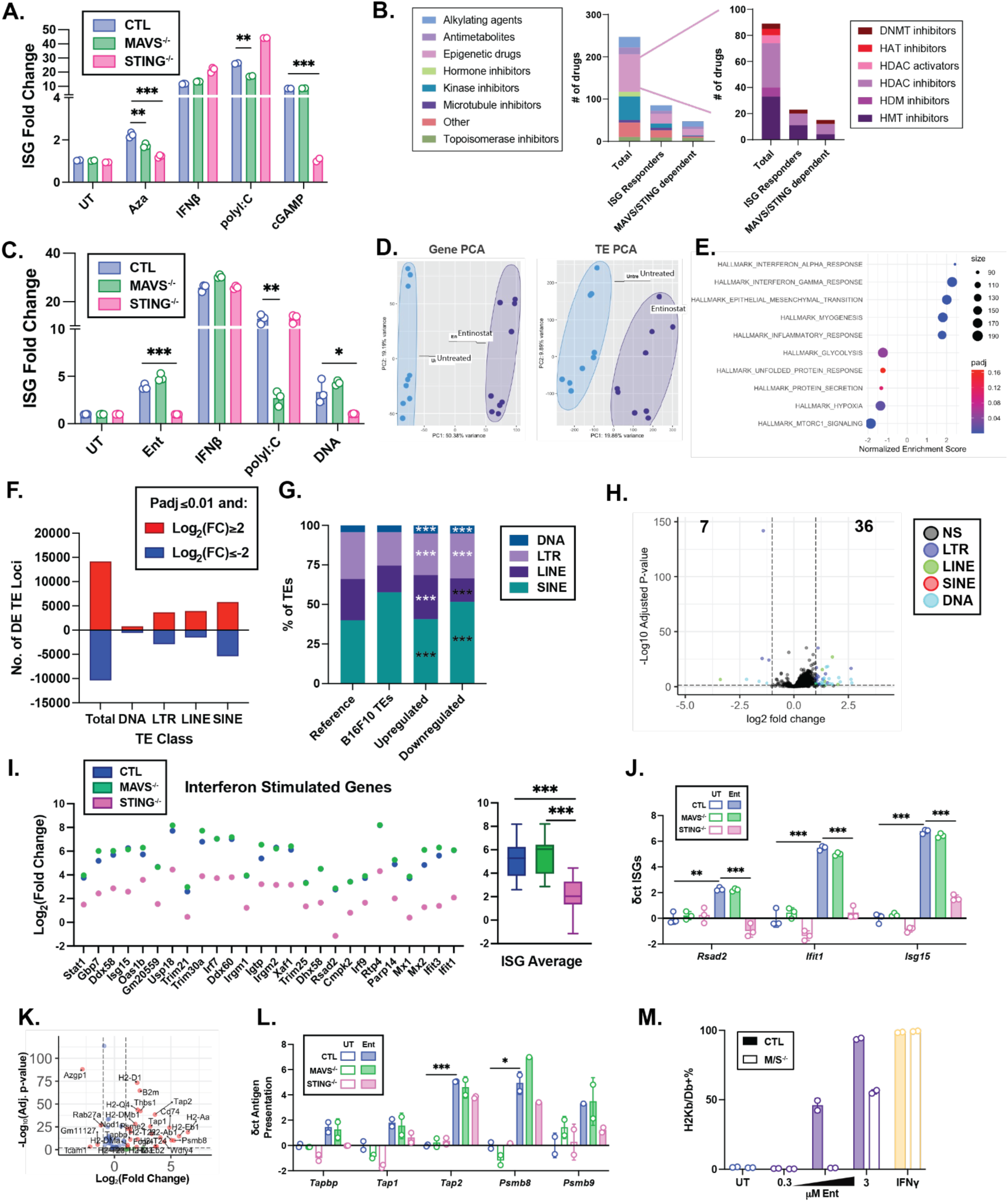
Screening identifies cancer drugs with viral mimicry activity. **(A)** Average ISG reporter fold change (relative to UT control) in B16 Blue CTL, MAVS^-/-^, and STING^-/-^ Aza-treated cells, with Aza response measured 5 days post-treatment and control (IFNβ, polyI:C, and DNA) responses measured 1-day post-treatment. **(B)** Drugs tested in B16 Blue ISG reporter cell-based screening, including total drugs screened (left) and focus on epigenetic drugs (right). ISG responders activated >2 fold change in ISG reporter expression (relative to UT control) 3-5 days post-treatment and MAVS/STING-dependent responses decreased ISG fold change >33% in MAVS^-/-^ or STING^-/-^ reporter cells compared to CTL. **(C)** Average ISG reporter fold change in B16 Blue CTL, MAVS^-/-^, and STING^-/-^ cells treated with the histone deacetylase inhibitor Entinostat (Ent). Ent response measured 5 days post-treatment and control (IFNβ, polyI:C, and DNA) responses measured 1-day post-treatment. **(D)** Unbiased clustering of total RNA sequencing from control (UT) and Ent (3uM, 4 days)-treated B16F10 cells based on principal component analysis using total gene (left) or TE (right) expression. **(E)** Pathway enrichment of Hallmark gene sets in total RNA sequencing from Ent-treated versus UT B16F10 cells. **(F)** Absolute number of significantly (Adjusted p-value; Padj<0.01) up (Log2(FoldChange); Log2(FC)>2) and down (Log2(FC)<-2)-regulated TEs in Ent-treated B16F10 cells, compared to UT controls. **(G)** Class distribution of TEs across the mouse reference genome, TE loci expressed in B16F10 cells (expressed in >2/26 RNA sequencing samples, with >10 total counts across all samples), and TEs significantly up- or down-regulated in Ent-treated B16F10 cells. **(H)** Differential expression of TE subfamilies by RNA sequencing (Log2(fold change)>|1| and Adjusted p-value<0.01) in Ent-treated versus UT samples, colored by TE class. **(I)** Differential expression of individual gene (left) and average (right) B16F10 ISG signature between Ent-treated and UT CTL, MAVS^-/-^ and STING^-/-^ cells. **(J)** Relative expression (normalized to *Hprt* and CTL UT control) of ISGs in Ent-treated B16F10 CTL, MAVS^-/-^, and STING^-/-^ cells (4 days, 3uM). **(K)** Differential expression of genes from the mouse gene ontology antigen processing and presentation biological process in Ent-treated B16F10 CTL relative to UT control (Adj. p-value<0.05 and Log_2_(fold change)>|1| in significantly differentially expressed genes, highlighted in red). **(L)** Normalized expression of genes involved in antigen processing in Ent-treated B16F10 cells across CTL, MAVS^-/-^, and STING^-/-^ genotypes (expression normalized to *Hprt* and CTL UT controls). **(M)** Frequency of MHC+ (H2-K^b^ or H2-D^b^) cells in B16F10 CTL and MAVS/STING^-/-^ (M/S^-/-^) cells following dose escalating Ent-treatment. **(A), (C), (J)** and **(L)** P-values calculated with unpaired T-test, (**G**) with hypergeometrical test. And **(I)** with paired T-test between shared genes across samples. P values are shown; * p < 0.05, ** p < 0.01, *** p < 0.001, **** p < 0.0001.

## Discussion

Together, this work identifies the viral mimicry response as a critical mediator of the therapeutic synergy between epigenetic therapy and cancer vaccination. Our findings build on previous work characterizing the upregulation of immunostimulatory TE expression following DNMTi treatment of cancer cells, leading to downstream IFN-I signaling^17,19,22^. In addition to describing the induction of dsRNA-forming TE, we identified a contribution of TE-encoded RT activity towards the IFN-I response induced by Aza treatment^23^. This viral mimicry state mediated key immunostimulatory effects of Aza treatment in cancer cells, including MHC and antigen processing gene upregulation. The immunostimulatory response to Aza treatment in cancer cells enabled therapeutic cancer vaccine efficacy *in vivo*, with signaling through the MAVS and STING viral mimicry pathways in cancer cells emerging as a critical mediator of combination therapy efficacy. While mitochondrial stress and mtRNA/DNA release are another source of self-nucleic acids that can activate MAVS and STING in other contexts^49,50^, our findings support a model in which Aza-induced MAVS/STING activation is primarily linked to TE derived cytosolic nucleic-acid sensing.

Mechanistically, we found that the viral mimicry state induced by Aza contributed to remodeling the TME towards an antitumoral phenotype, characterized by a reduction of Arg1+, Spp1+ tumor-associated macrophage with immunosuppressive activity^51,52^ and promoted macrophage transcriptional states previously associated with favorable clinical outcome^47^. These changes coincided with enhanced proliferation within the TME of T cell clones associated with vaccine response and increased cancer cell detection by CD8 T cells, ultimately resulting in improved tumor control.

Recent studies have identified T cell functionality as a key determinant of clinical responses to mRNA cancer vaccines^5^, highlighting the need for strategies that enhance tumor-specific T cell function alongside vaccination. These data identify TE-mediated responses to epigenetic therapy as a modality with the ability to increase antigen-specific T cell proliferation and function. Consistent with this broader concept, the ability of Aza to enhance the efficacy of a peptide-based SNAPvax formulation suggests that this synergy is not restricted to mRNA-LNP vaccination, although its applicability to additional platforms, including DNA or viral-vector vaccines, will require future platform-specific optimization.

Further, through a reporter-based approach, we identified multiple cancer therapies with the potential to induce viral mimicry responses and enhance cancer vaccination through similar mechanisms^23,53–55^. These observations add to the growing body of evidence demonstrating that diverse therapeutic modalities beyond epigenetic therapies can induce viral mimicry responses in cancer. Although these agents act through distinct primary mechanisms, they can converge on shared pathways that promote TE reactivation, including p53 activation, dysregulated RNA processing and alternative splicing, or remodeling of DNA and histone methylation landscapes^55^. Collectively, these findings suggest the induction of viral mimicry may represent a broadly accessible strategy for enhancing responses to cancer vaccination.

Several clinical trials have explored combining cancer vaccination with epigenetic therapy, but with limited therapeutic success^56–59^. These trials were motivated by multiple rationales, including the ability of DNMT inhibition to increase expression of vaccine targets^57,60–64^ or its direct effect on T cells to reinvigorate antitumoral responses^65–67^. Our findings suggest additional criteria for identifying patients most likely to benefit from this approach. By comparing therapeutic responses between WT cancer cells and cells lacking intracellular nucleic acid pathways, we uncover a critical role for viral mimicry in enabling efficient synergy between epigenetic therapy and cancer vaccination. Accordingly, treatment-induced TE upregulation and subsequent ISG response may serve as biomarkers of therapeutic responsiveness. Conversely, patients with tumors that do not mount an innate immune response following epigenetic therapy may be less likely to benefit from this strategy. Finally, patients with tumors displaying constitutive viral mimicry signaling may better respond to vaccine monotherapy. Our data further suggest that optimal therapeutic efficacy may require temporal separation between vaccination and epigenetic drug treatment, such that viral mimicry induction increases tumor susceptibility to vaccine-induced immune response rather than functioning as an adjuvant during the T cell priming phase.

Further studies are necessary to identify tumor profiles that are likely to respond favorably to TE-inducing therapies. Indeed, many tumors evolve to upregulate negative regulators of TE immunogenicity like ADAR1 or silence IFN-I signaling, which may make them poor candidates for therapies designed to boost tumor immunogenicity using TE sensing^36,43,68,69^. Ultimately, our study establishes viral mimicry induction as a potent strategy to license therapeutic cancer vaccination.

## Limitations of the study

This study establishes that epigenetic induction of viral mimicry can enhance therapeutic cancer vaccine efficacy across multiple preclinical tumor models. However, several limitations should be considered.

First, although we evaluate several preclinical tumor models, these models do not fully capture the heterogeneity of human cancers, including differences in tumor evolution, stromal composition, and prior therapy exposure. In addition, the TE landscape that shapes viral mimicry differs substantially between mouse and human genomes, and the specific TE families engaged by DNMT inhibition may therefore not be directly conserved. Future studies in additional spontaneous and patient-derived models will be important to define the tumor contexts in which this strategy is most effective.

Second, although our work focuses primarily on mRNA-LNP vaccination, we also show that Aza can improve the efficacy of a peptide-based vaccine formulation, suggesting that the synergy is not restricted to a single vaccine platform. Nevertheless, we did not systematically compare vaccine modalities, antigen formats, doses, routes, or treatment schedules. Whether similar effects extend to other vaccine platforms and regimens will require future investigation.

Finally, the translational implementation of this strategy will require careful definition of dose, timing, and safety. DNMT inhibitors may have effects on stromal cells and immune cells, and the optimal schedule for inducing tumor-intrinsic viral mimicry while preserving vaccine-induced T cell function remains to be established. Although our data provide a mechanistic rationale for combining epigenetic therapy with therapeutic cancer vaccination, clinical studies will be needed to determine whether this approach improves vaccine responses in patients.

## Materials and Methods

### Cell culture and generation of knockouts

B16F10 cell lines were purchased from ATCC and cultured in DMEM media supplemented with 10% FBS, 1%P/S, 1% NEAA, 1% Sodium Pyruvate, and 2% HEPES. B16 Blue cells had additional zeocin added in the culture media (100μg/mL) to maintain selection of the reporter construct.

To generate a chronic viral mimicry-conditioned B16F10 cell line, B16F10 cells were seeded at approximately 50% confluency into 6-well plates and allowed to adhere overnight at 37°C. The following day, cells were treated with either PBS or 0.4 µM Aza. After 24 hours of drug exposure, cells were harvested, replated in fresh culture medium, and allowed to recover for four days prior to the next treatment cycle. This treatment-recovery regimen was repeated for 7 cycles, with the Aza concentration doubled at each successive cycle (0.4, 0.8, 1.6, 3.2, 6.4, 12.8, 25.6 µM). Cells adapted to this escalating-dose regimen were further maintained in aza-free culture medium and subsequently used as the chronic viral mimicry-conditioned cell line for *in vivo* experiments.

B16F10 Ovalbumin-expressing (B16F10 Ova) cells were generated through lentiviral transduction of a construct encoding the full ovalbumin protein under the control of the EF1α constitutively active promoter. Following antibiotic selection of construct-expressing cells with 100μg/mL Hygromycin, single cell clones were generated and presentation of the Ova-encoded peptide SIINFEKL on MHC (H2-K^b^-SIINFEKL) was confirmed through flow cytometry for the selected monoclonal cell line.

Knockouts for the MAVS and STING nucleic acid sensing pathways and for IFNAR were generated on each of the B16F10 wild-type, B16F10 Ova, or B16 Blue cell lines, with knockouts for the neuron-restricted MOG gene serving as control (CTL). Knockouts were generated by CRISPR-Cas9 targeting of the murine *Mog*, *Mavs*, *Sting, and Ifnar1* genes followed by homologous recombination leading to insertion of a puromycin resistance cassette. Knockout cells were cultured in media containing 1ug/mL puromycin for continuous selection during cell expansion but removed for active experiments.

Dual MAVS/STING^-/-^ (M/S^-/-^) cells were generated from B16F10 MAVS^-/-^ cells transfected with STING-targeting CRISPR-Cas9 knockout plasmids, and single-cell clones were sorted based on expression of a GFP reporter indicating active CRISPR-Cas9 activity. For *in vivo* experiments, to remove the potentially immunogenic expression of red fluorescence protein (RFP) contained in the knockout puromycin resistance gene cassette, cells were transfected with Cre recombinase mRNA to remove the resistance cassette. Loss of RFP expression was confirmed through fluorescence microscopy and single-cell clones were subsequently generated and puromycin sensitivity validated to confirm removal of the RFP antibiotic resistance gene cassette. RT-qPCR for ISG expression following transfection with MAVS and STING agonists polyI:C and cGAMP were used to confirm expected immune reactivity.

To rescue MAVS/STING expression in M/S^-/-^ B16F10 cells, we cloned a plasmid encoding both murine MAVS and STING under EF1A promoter. The plasmid was transfected into B16F10 M/S^-/-^ cells, and the resulting cell line was selected and cultured in media containing 1µg/mL puromycin.

### Total RNA Sequencing Analysis

Samples submitted for transcriptomic analysis were generated by treating B16F10 CTL, MAVS^-/-^, or STING^-/-^ cells with Aza (300nM for 4 days), IFNβ (100 U/mL for 6 hours), or leaving cells untreated in triplicate followed by RNA extraction and ribosomal RNA depletion. Total RNA sequencing with estimated read depth of 30 million 150 base pair long paired-end reads was performed using the Illumina platform (NovaSeq S1 Flowcell 300 Cycles V1.5).

Once sequenced, reads were checked for quality and adaptor sequences using FastQC^70^ and the nextera adaptors were trimmed using TrimGalore 0.6.6^71^. Alignment and quantification of genes was performed using STAR 2.7.10a and TEs was done using SQuIRE^72^ and mouse reference mm39, using expectation maximization to assign reads that align to multiple regions of the genome to their most likely origin. TEs were filtered to keep only those belonging to the LINE, SINE, LTR, and DNA classes that were expressed in at least two samples with a total of 10 reads or more across all samples and a quality score of >50% in at least one sample. Principle component analysis revealed one Aza-treated CTL sample which clustered separately from the rest and manual inspection of gene counts revealed highly variable expression patterns, leading to exclusion of this sample from further analysis.

Differential expression analysis was conducted using DEseq2 to systematically evaluate transcriptional changes following treatment. Following Log_2_(FoldChange) calculation of CTL Aza-treated samples compared to UT, genes were ranked and enrichment of genes belonging to the mouse Hallmark pathways was assessed using Gene Set Enrichment Analysis. To further examine IFN-I signaling and antigen presentation responses, enrichment of the Hallmark interferon alpha gene set and differential expression of genes belonging to the antigen processing and presentation Gene Ontology pathway (GO:0019882) was performed (Log_2_(FoldChange) cutoff of 1 and adjusted p-value cutoff of 0.05).

Principal components analysis (PCA) was performed using R package FactoMineR 2.11 applied to all RNA expression in Fragments Per Kilobase of transcript per Million mapped reads (FPKM) of TEs and genes and filtered by: Squire quality score of at least one sample >=50, expressed at least in 2 samples and a sum of all samples of >10 FPKM. Heatmap-clustering of samples is done using the R package pheatmap 1.0.12 with a selection of the most variant filtered (as for PCA) TE expression in FPKM (N=5000) using coefficient of variation (standard deviation divided by the mean of each TE).

Differential expression analysis of TEs was performed using DESeq2, incorporating both repeat and gene analyses in the model construction, followed by subsetting on TEs that meet the filtering criteria defined above (belonging to the LINE/LTR/SINE/DNA classes and expressed in at least two samples with more than 5 reads) and using cutoffs of |Log_2_(Fold Change)|>2 and adjusted p-value<0.01 to define significantly differentially expressed TEs.

Double-stranded RNA TEs (dsRNA TEs) were defined as TEs containing inverted repeat sequences with high likelihood to form dsRNA when transcribed. This was calculated using dsRNA force calculation for a 3kb window across the mouse genome according to Sulc et al^35^. To identify dsRNA TEs, genomic regions with a dsRNA force score>0.5 were overlapped with TE coordinates according to RepeatMasker and TEs containing a complete 3kb region with a high dsRNA force were considered ‘dsRNA TEs’. GSEA was used to perform enrichment analysis comparing differential expression of dsRNA TEs following Aza treatment across all cell genotypes to differential expression of all filtered TEs.

To identify TEs encoding potentially functional reverse transcriptase (RT) enzymes, we analyzed open reading frames annotated in the gEVE database^39^ and subsetted on those predicted to encode polymerase proteins exceeding 800 amino acids in length, following the methodology established by Wu et al^23^. TEs significantly upregulated following Aza treatment (Log_2_(FoldChange)>2 and adjusted p-value<0.01) were filtered to identify TEs encoding RTs.

To establish a robust interferon response signature, we identified interferon-stimulated genes (ISGs) as transcripts demonstrating significant upregulation (Log_2_(Fold Change)≥1, adjusted p-value≤0.01) in response to IFNβ treatment across all knockout cell lines. The IFN-I response was examined by calculating differential expression of the ISG signature in Aza-treated cells relative to UT controls in the same cell line, across CTL, MAVS^-/-^ and STING^-/-^ cells.

The contribution of MAVS/STING signaling to treatment response was evaluated by examining genes significantly upregulated following Aza treatment in CTL knockout cells (Log_2_(FoldChange)>1, adjusted p-value<0.01). For each upregulated gene, the Log_2_(FoldChange) was calculated comparing Aza-treated CTL versus MAVS^-/-^ and STING^-/-^ samples, respectively, defining genes with a greater than 1 Log_2_(FoldChange) in Aza-treated CTL compared to MAVS/STING^-/-^ cells as MAVS or STING-dependent.

For bulk RNA barcoding and sequencing (BRB-seq), cells cultured *in vitro* were trypsinated and washed twice with PBS. The resulting cells were resuspended in DNA/RNA Shield (Zymo Research) and submitted to Plasmidsaurus sequencing service following the provider instructions. Single cells from *in vivo* samples were resuspended in TRIzol Reagent (Invitrogen) and extracted for RNA using Direct-zol RNA Miniprep kit (Zymo Research). The extracted RNA was maintained in SEQguard Dino Preserve (GENOVIS) following manufacturer’s instructions and submitted to Plasmidsaurus sequencing service. Briefly, Plasmidsaurus RNAseq utilizes Illumina sequencing and a 3’ end counting approach. For sequencing library preparation, RNA was converted into complementary DNA (cDNA) via reverse transcription and second-strand synthesis, followed by tagmentation, library indexing, and amplification.

### RT-qPCR

For confirmation of knockout specificity, B16F10 MOG^-/-^, MAVS^-/-^, and STING^-/-^ cells were plated and allowed to adhere before adding treatment. Cells were transfected with innate immune ligands (100 ng/mL high molecular weight polyI:C and 1ug/mL cGAMP) or treated with 100 U/mL IFNβ and collected 8 hours after treatment. For *in vivo* tumor samples, single cell suspensions were normalized by cell number and pooled. Samples were lysed in TRIzol reagent followed by RNA extraction according to manufacturer instructions using a Direct-zol RNA Microprep kit from Zymo Research, including a DNAse treatment to remove any DNA signal. Extracted RNA quantity was normalized across samples and reverse transcribed into complementary DNA using RNA to cDNA EcoDry Premix. Reverse transcriptase quantitative polymerase chain reactions (RT-qPCRs) were performed using TaqMan Fast Advanced Master Mix and primer-probe pairs corresponding to murine housekeeping gene *Hprt*, ISGs *Ifit1, Ifit2, Ifit3, Isg15, Rsad2, Irf7,* and *Stat1* as well as the genes involved in antigen processing and presentation *Tap1, Tap2, Tapbp, Psmb8,* and *Psmb9.* For IFNAR^-/-^ and MAVS/STING rescue experiments, RT-qPCR experiments were performed using PowerTrack SYBR Green and murine primers provided in the method section. Reactions were performed on a CFX Opus 384 machine from BioRad and relative gene expression was quantified by subtracting gene expression from that of the housekeeping gene per sample, and normalizing to average expression in UT control samples, yielding a delta of expression on a Log_2_ scale.

### In vivo Tumor Engraftment, Treatment, and Sample Processing

C57BL/6 mice were engrafted subcutaneously with syngeneic B16F10 CTL (2x10^5^), dual MAVS/STING^-/-^ (M/S^-/-^, 2x10^5^), or MC38 (5x10^5^) cells in the right flank. Balb/c mice were engrafted subcutaneously with syngeneic CT26 *Msh2*^-/-^ (2x10^5^) or A20 (2x10^6^) cells in the right flank. Mice were anesthetized prior to tumor engraftment and vaccine dosing using intraperitoneal injection of ketamine/xylazine solution (20%/10% in water, 0.1 mL/25g body weight).

Vaccination with 5μg LNP encapsulated mRNA (produced according to the protocol described in Karekar et al.^41^) was administered in 50μL PBS via retro-orbital injection. SNAPVax vaccine was formulated and manufactured by Barinthus Biotherapeutics. 40µM SNAPVax was administered in 50µL PBS via retro-orbital injection. Tumor-bearing C57BL/6 mice were treated with 5mg/kg Aza via intraperitoneal injection, and tumor-bearing Balb/c mice were treated with 1.5mg/kg Aza. The tumor area was monitored with a caliper three times a week. For survival studies, tumor-bearing mice were assessed continuously until the endpoint when tumor area reached 100mm^2^ or when body score decreased, as measured by reduced movement or responsiveness.

For the B16F10 lung metastasis model, C57BL/6 mice were intravenously injected with 5x10^5^ B16F10 wild-type cells in 200µL PBS through tail veins after brief warmup with an infrared lamp. On day 3 and 8 after tumor engraftment, tumor-bearing mice were vaccinated with 5µg LNP encapsulated mRNA retro-orbitally as aforementioned. 1.5 mg/kg Aza was administered intraperitoneally on day 11-14. Tumor-bearing mice were continuously monitored throughout the study for their general appearance and body weight. Termination criteria were defined as moribund/dead appearance or body weight loss over 20%.

Mice were euthanized via CO_2_ inhalation and cervical dislocation. Tumor tissue was isolated immediately following anesthesia and processed using a GentleMACS dissociator according to the Miltenyi Biotec mouse tumor dissociation kit using the m_TDK_1 protocol and filtered at 70μm to create a single cell suspension.

### Flow cytometry

For measurement of cancer cell responses to epigenetic treatment *in vitro*, B16F10 cells were seeded and allowed to adhere for 6-12 hours prior to Aza or Ent treatment (300nM-10µM, by 3-fold dilution). Cells were collected 5 days post-treatment by trypsinization followed by flow cytometry staining. IFNβ (100 U/mL) and IFNγ (50 U/mL) positive controls were added 24 hours prior to cell collection where appropriate.

For detection of ISG-encoded BST2 protein and MHC alleles H-2K^b^ and H-2D^b^, surface staining (1:400) was performed at 4°C for 25 minutes in the presence of Live/Dead Aqua viability dye (1:800). For intracellular detection of the melanoma-associated Tyrp1 protein, cells were stained for viability as described, followed by fixation in 2% PFA for 30 minutes. Cells were permeabilized through repeated washes in the permeabilization buffer and incubated with primary anti-TRP1 (1:500) for 1 hour at 4°C followed by an anti-Rb IgG secondary antibody (1:500) with the same incubation conditions. The TE-encoded L1 ORF1p staining (1:1000 primary antibody dilution) followed the same protocol, and cells stained without primary antibody were used to detect non-specific background. MuLV envelope protein expression was assessed using hybridoma supernatant containing anti-MuLV envelope antibodies^73^ (1:8 dilution, 30 minutes), followed by PE-conjugated anti-rat IgG secondary antibody (1:500, 30 minutes).

For measurement of the impact of epigenetic treatment on cancer cells *in vivo* tumors were processed to a single cell suspension as described, and CD45 was included as part of surface staining alongside BST2, H-2K^b^ and H-2D^b^ to allow identification of the non-immune tumor compartment. To assess the immune infiltrate of tumors, surface staining for CD45, CD3, CD4, and CD8 (all 1:400 for 30 minutes at 4°C) alongside viability staining allowed identification of T cell populations. Tetramer staining for Tyrp1-reactive T cells followed an optimized staining protocol described by Dolton et al^74^. Briefly, cells were pre-treated with 50nM dasatinib for 30 minutes at room temperature. Tetramers (0.5 µL per well, based on prior titrations) were added and incubated for 30 minutes at 4°C. After washing, cells were stained with Live/Dead Aqua (1:800) and fluorophore-conjugated antibodies against CD45, CD3, CD4, and CD8 (all at 1:400 except CD8 at 1:800) for 25 minutes to identify T cell populations.

For experiments assessing T cell function by re-stimulation, cells were surface stained for viability and T cell markers as described previously, followed by fixation (2% PFA for 30 minutes), permeabilization, and intracellular staining in permeabilization buffer for IFNγ and TNFα (1:200 for 30 minutes at 4°C). For tetramer and cytokine staining, fluorescence minus one control samples were included to help define positive populations from the true negative.

### Western blotting

Cell lysates denatured by heating, then were resolved by SDS–PAGE and transferred to PVDF membranes. Membranes were blocked in 5% milk and incubated with the indicated primary antibodies overnight at 4°C, followed by HRP-conjugated secondary antibodies. Chemiluminescent signal was detected on film.

### Reverse transcriptase inhibitor treatment

Cells were incubated overnight with 30uM 3TC prior to Aza or Ent treatment and fresh 3TC was added two days after Aza was added.

### Ex vivo T cell co-culture assays

To measure killing of target cancer cells by vaccine-induced T cells, the incucyte culture imaging system was used to measure growth of B16F10 cells expressing the mCherry fluorescence protein under various culture conditions. B16F10 mCherry cells were pre-treated with 300nM Aza for two days before being trypsinized, collected, and re-plated in a flat-bottom 96-well plate at a concentration of 2x10^3^ cells/well and left to attach overnight, alongside identically treated B16F10 mCherry cells without Aza treatment. Three days after the start of Aza treatment, spleens were harvested from control mice and mice vaccinated with a prime-boost regimen of 5µg doses of mRNA LNP vaccine, five days apart (spleen harvested four days after boost). Spleens were mechanically dissociated using the gentleMACS m_spleen_1 protocol in 10mL of RPMI followed by filtration at 100µm. Splenocytes were resuspended in ACK lysis buffer and re-filtered before using the Miltenyi mouse pan-T cell isolation kit II to separate T cells from whole splenocytes by negative bead isolation. T cells were added to plated B16F10 mCherry cells at an effector:target ratio of 30:1 and cultured in T cell media (RPMI+Glutamax with 10% FBS, 2% HEPES, 1% NEAA, 1% Sodium Pyruvate, and 0.1% B-mercaptoethanol) with 50 U/mL human interleukin-2 and 5µg/mL anti-CD28. Cancer cell growth in the co-culture was measured by imaging every two hours and quantifying the average percentage change in red objects (identifying mCherry-expressing cancer cells from T cells) across the two replicates per condition.

To assess the impact of MAVS and STING signaling on T cell recognition of cancer cells, B16F10 cells expressing the immunogenic protein Ova were co-cultured with Ova-specific OT-I T cells. Similar to the Incucyte system, B16F10 Ova CTL, MAVS^-/-^, and STING^-/-^ cells were pre-treated with 1µM Aza or left untreated for two days prior to being collected and re-plated in a 24-well plate (5x10^4^ cells per well). Splenocytes from a transgenic OT-I mouse were processed as described above and left to rest overnight in T cell media containing 100 U/mL human interleukin-2. On the third day after Aza treatment of B16F10 cells was added, 2x10^6^ OT-I splenocytes were added to the attached B16F10 cells alongside 5µg/mL anti-CD28, 1µL/mL Golgi-Plug and 0.66µL/mL Golgi-Stop for nine hours before being collected for intracellular cytokine flow cytometry. Splenocytes with no exposure to B16F10 cells and those treated with 100 ng/mL PMA and 1µg/mL Ionomycin were used as controls.

### Single Cell RNA Sequencing

Four B16F10 CTL or M/S^-/-^ control-treated or tumors treated with vaccination in combination with Aza were weight-normalized and pooled followed by processing (described above) to create a single cell suspension. Live, CD45+ tumor cells were enriched by flow cytometry sorting and submitted for single cell 5’ RNA sequencing with paired T cell receptor sequencing (TCR-Seq) using the 10x Chromium v3 platform.

For each sample, unfiltered feature-barcode matrices were obtained by processing the raw and demultiplexed FASTQ files through Cell Ranger v.9.0’s ‘count’ pipeline using the default parameters, using the pre-built GRCm39 mouse assembly with the corresponding GENCODE Release 36 gene annotation. TCR-seq reads were similarly processed using Cell Ranger v9.0’s scVDJ-seq pipeline. Aligned scRNAseq data was analyzed using the standard Seurat workflow (Version 5.1.0) in R. Cells were filtered to have <5% mitochondrial genes and nFeature_RNA between 200 and 8000. A concatenated Seurat Object was created using IntegrateLayers, with the method ‘RPCA Integration’. The integrated object was subsequently normalized with NormalizeData, variable features identified with FindVariableFeatures (n=2000), and scaled with ScaleData. Dimensionality of principal component analyses was determined using an elbow plot, identifying how many dimensions are required before the information per component drops off. Resolution was determined by which value resulted in clear cell-type segregation between known populations. All filtered cells were initially clustered with 4 dimensions and resolution of 0.4, resulting in identification of a single cluster with high differential expression of the cancer cell-specific gene *Ptprc* and various melanocyte gene markers. Following removal of this cluster, annotated as cancer cells, the remaining *Ptprc* low cells (labelled as immune cells) were re-clustered using 10 dimensions and resolution of 0.3. Following manual annotation of the clusters based on expression of key lineage-defining genes, the resulting clusters were separated into monocyte/macrophage, neutrophil and dendritic cell populations (labelled myeloid cells) and T/Natural killer and B cells (labelled lymphoid cells) for more granular sub-clustering and population definitions. The resulting myeloid cells were re-clustered with 10 dimensions and resolution 0.2 while the lymphoid cells were re-clustered with 8 dimensions and resolution of 0.3. The complete marker genes used for annotation for defining each population is listed in Figure 4J, 4O, S4L.

Differential expression analysis was performed on the cancer cell cluster by running FindMarkers with a min.pct threshold of 0.25. The resulting differential gene expression was ranked, and gene set enrichment analysis was run against the mouse Hallmark gene pathways using GSEA to identify the top five most enriched and de-enriched pathways between cancer cells across samples. A similar differential gene expression analysis was performed on all tumor associated macrophage populations identified following myeloid sub-clustering (min.pct threshold of 0.25), and the resulting volcano plots were manually annotated with a list of genes relevant for macrophage function and phenotype.

To further examine IFN-I signaling in cancer cells across treatment conditions, the previously identified B16F10-specific ISG signature (identified through total RNA sequencing analysis) was mapped onto the cancer cell cluster as a module score. The distribution of normalized module expression across cells between different treatment conditions was compared using a Wilcoxon ranked-sum test with Benjamini-Hochberg correction for multiple comparisons.

Shared T cell specificity across samples was assessed by identifying any shared TCR-beta sequences between T cells from different treatment conditions. The absolute number of T cells with the corresponding shared TCR-beta sequences was quantified per sample and these cells were mapped back to their phenotypic cluster of origin according to lymphoid sub-clustering.

Raw FASTQ reads were aligned to Cell Ranger’s pre-built GRCm39 mouse assembly with the corresponding GENCODE Release 36 gene annotation, using a custom-built Snakemake pipeline for STAR Solo alignment and SoloTE quantification. Given the nature of TE multimapping, we optimized STAR Solo with the following additional commands to capture repeat elements with high sensitivity at a locus-level: ‘--outFilterMultimapNmax 100 --winAnchorMultimapNmax 100 --outMultimapperOrder Random --outSAMmultNmax 1 --runRNGseed 777 --outFilterScoreMin 30 --soloCBmatchWLtype 1MM_multi_Nbase_pseudocounts --soloUMIfiltering MultiGeneUMI_CR --soloUMIdedup 1MM_CR --soloType CB_UMI_Simple --soloBarcodeMate 1 --clip5pNbases 39 0 --soloCBstart 1 --soloCBlen 16 --soloUMIstart 17 --soloUMIlen 10 --soloCBwhitelist 3M-5pgex-jan-2023.txt --outSAMattributes NH HI nM AS CR UR CY UY CB UB GX GN sS sQ sM --outSAMtype BAM SortedByCoordinate’. The aligned BAMs were further aligned to the mm39 repeatmasker annotation, using the SoloTE pipeline. For each sample, only the TE features from the unfiltered feature-barcode matrices were imported. TEs were treated as a multi-modal feature for each sample, and added as a Layer separate to the Cell Ranger gene counts in the integrated Seurat object. TE% was calculated based on the number of TE counts per cell / TE counts + gene counts. A second round of quality control was employed based on TE counts, and cells were removed if the TE% exceeded 1.5 times the interquartile range (IQR). The TE layer was subsequently normalized with NormalizeData, variable features identified with FindVariableFeatures (n=2000), and scaled with ScaleData. TEs were analyzed separately at the locus, subfamily, and family levels. For each level, TE markers were identified for pre-identified clusters using Seurat’s FindAllMarkers function.

### B16 Blue Screening and ISG Measurement

Cells were plated 8 hours before treatment to allow cells to adhere. B16 Blue cells were treated with drugs (full list in supplemental table 1) at 10-fold increasing concentrations from 1nM-10uM in 96-well plates. ISG response was measured by sampling the supernatant at days 3, 4, and 5 post-treatment and incubating with quanti-blue reagent for 6 hours at 37°C. Reporter expression was measured by absorbance at 650nm by a spectrophotometer and normalized to the average absorbance across the untreated wells of that cell type. Drugs were classified as ‘ISG responders’ if they induced a ≥2-fold change in absorbance of treated Mog^-/-^ cells compared to UT at any time point post-treatment. For dependency analysis, responses were classified as Mavs or Sting-dependent if the knockout lines showed a ≥33% reduction in signal compared to the control Mog^-/-^ cells. Significant differences in ISG fold change were assessed using a Student’s T-test.

### Immunofluorescence Detection of Cytosolic Nucleic Acids

For immunofluorescence staining, glass coverslips were placed into 12-well plates and sterilized by incubation in 100% ethanol for 1 hour, followed by UV irradiation for 1 hour. B16F10 cells were then seeded onto the sterilized coverslips and allowed to adhere overnight at 37°C prior to Aza treatment.

To detect cytoplasmic nucleic acids, cell membranes were stained with Alexa Fluor 555-conjugated Wheat Germ Agglutinin (WGA; 1:200) for 10 minutes at 37°C. Cells were washed with PBS and fixed with 4% paraformaldehyde for 20 minutes at room temperature. Following fixation, cells were incubated in the permeabilization buffer (PBS with 0.5% bovine serum albumin and 0.3% TritonX-100) for 30 minutes at 4°C. Cells were then incubated overnight at 4°C with either mouse anti-dsDNA (35I9) or anti-dsRNA (J2) primary antibody diluted 1:1000 in the permeabilization buffer. The following day, coverslips were washed three times with PBS and incubated for 2 hours at room temperature with Alexa Fluor 488-conjugated anti-mouse IgG2a secondary antibody (1:1000 in permeabilization buffer). Coverslips were subsequently washed three times and stained with DAPI (1:1000 in PBS) for 10 minutes at room temperature. Coverslips were mounted onto slides using ProLong Gold Antifade Mountant with DAPI and cured at room temperature for 48 hours prior to imaging on the Zeiss LSM 780 confocal microscope.

Image analysis was performed using Fiji (ImageJ). For dsRNA quantification, regions of interest (ROIs) corresponding to individual cells were generated from the WGA membrane signal, and the mean dsRNA fluorescence intensity within each ROI was reported. For cytoplasmic dsDNA quantification, cytoplasmic ROIs were generated by subtracting DAPI-positive nuclear regions from WGA-defined ROIs. Mean dsDNA fluorescence intensity within the resulting cytoplasmic ROIs was then reported.

### Olink Proteomics

To quantify secreted proteins following Aza treatment, 5 x 10^4^ B16F10 CTL and M/S^-/-^ cells were seeded into 6-well plates. The following day, culture medium was replaced with 2 mL of fresh medium containing either vehicle control or 1 µM Aza. After 96 hours of treatment, conditioned media was collected and centrifuged at 500 x g for 5 minutes to remove cellular debris and non-adherent cells. The resulting supernatants were transferred to fresh tubes and centrifuged at 16,000 x g for 10 minutes at 4°C. Clarified supernatants were analyzed using the Olink Target 48 Mouse Cytokine Panel according to manufacturer’s instructions. Normalized protein expression (NPX) values were calculated using Olink’s standard normalization workflow, in which cycle threshold values for each analyte were normalized to the extension control and median interplate control, followed by application of assay-specific correction factors.

## Key Resources Table

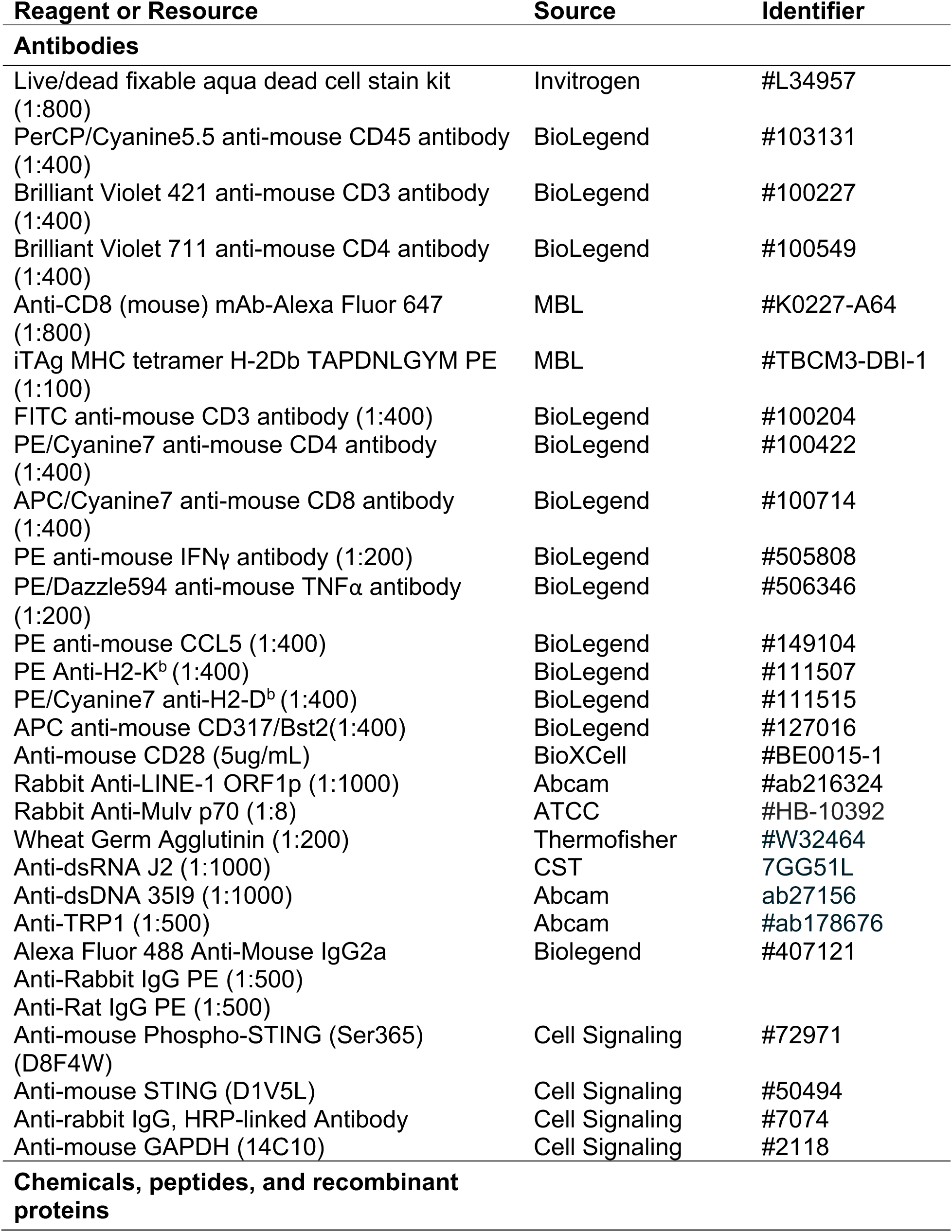
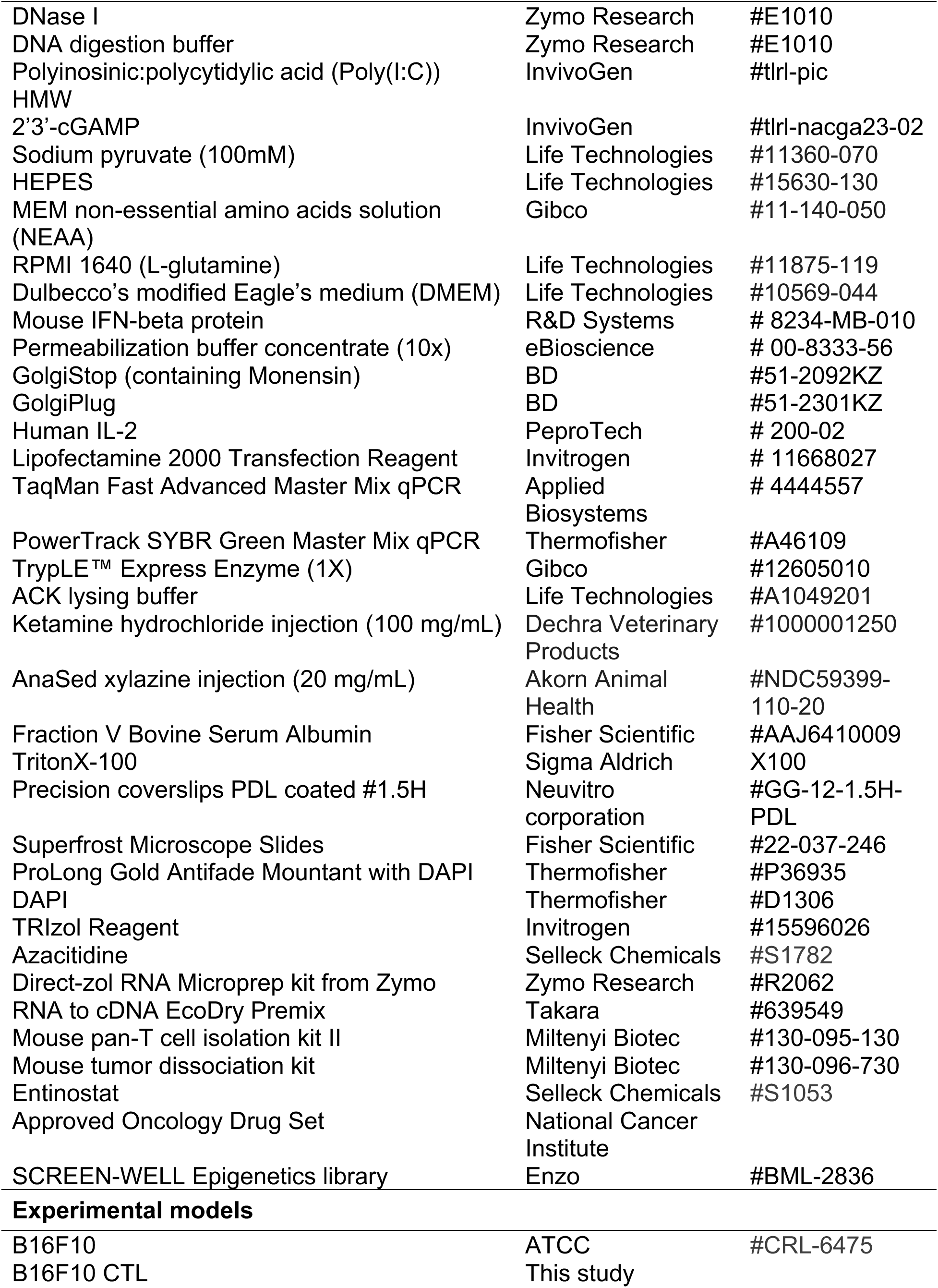
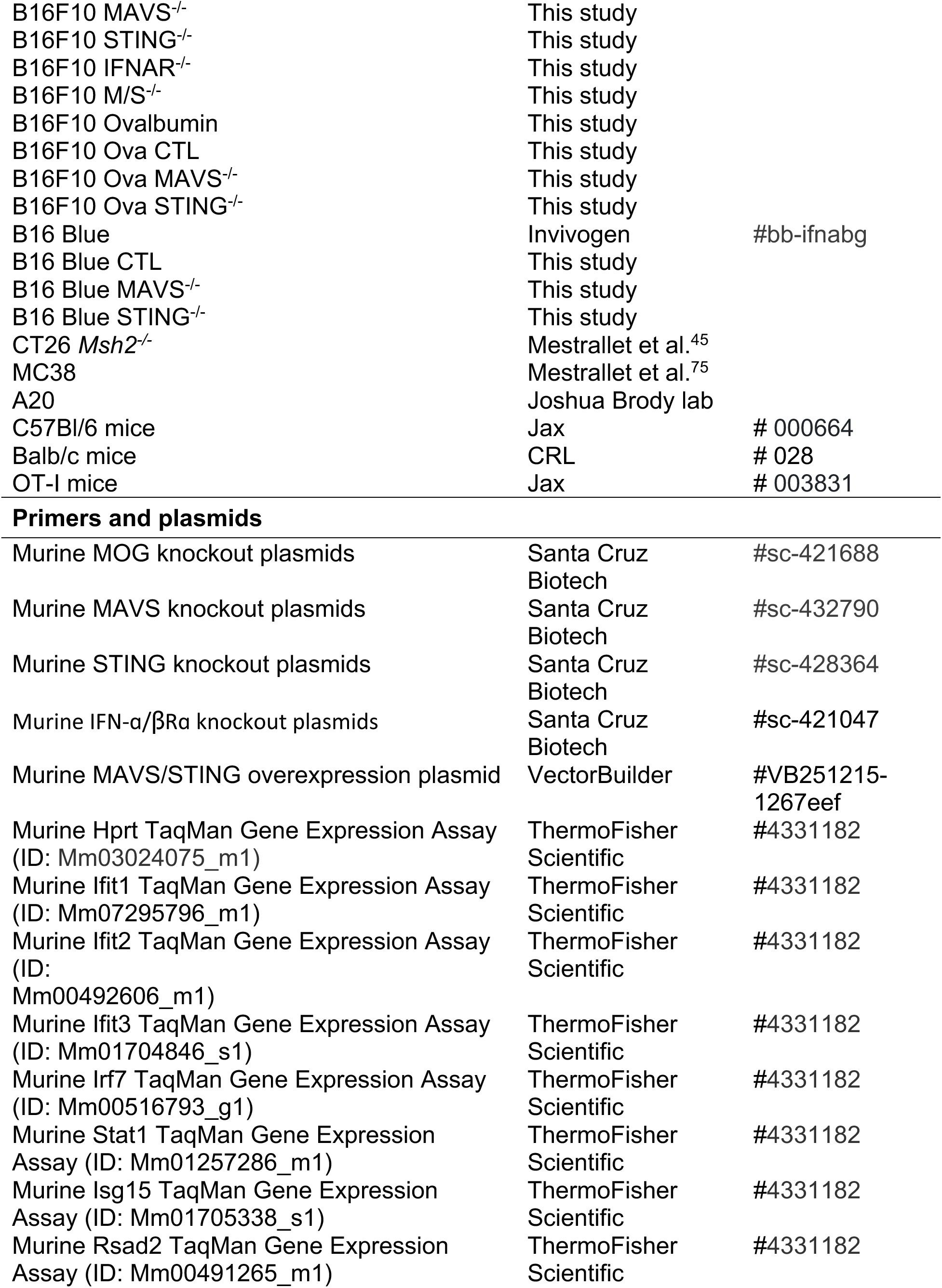
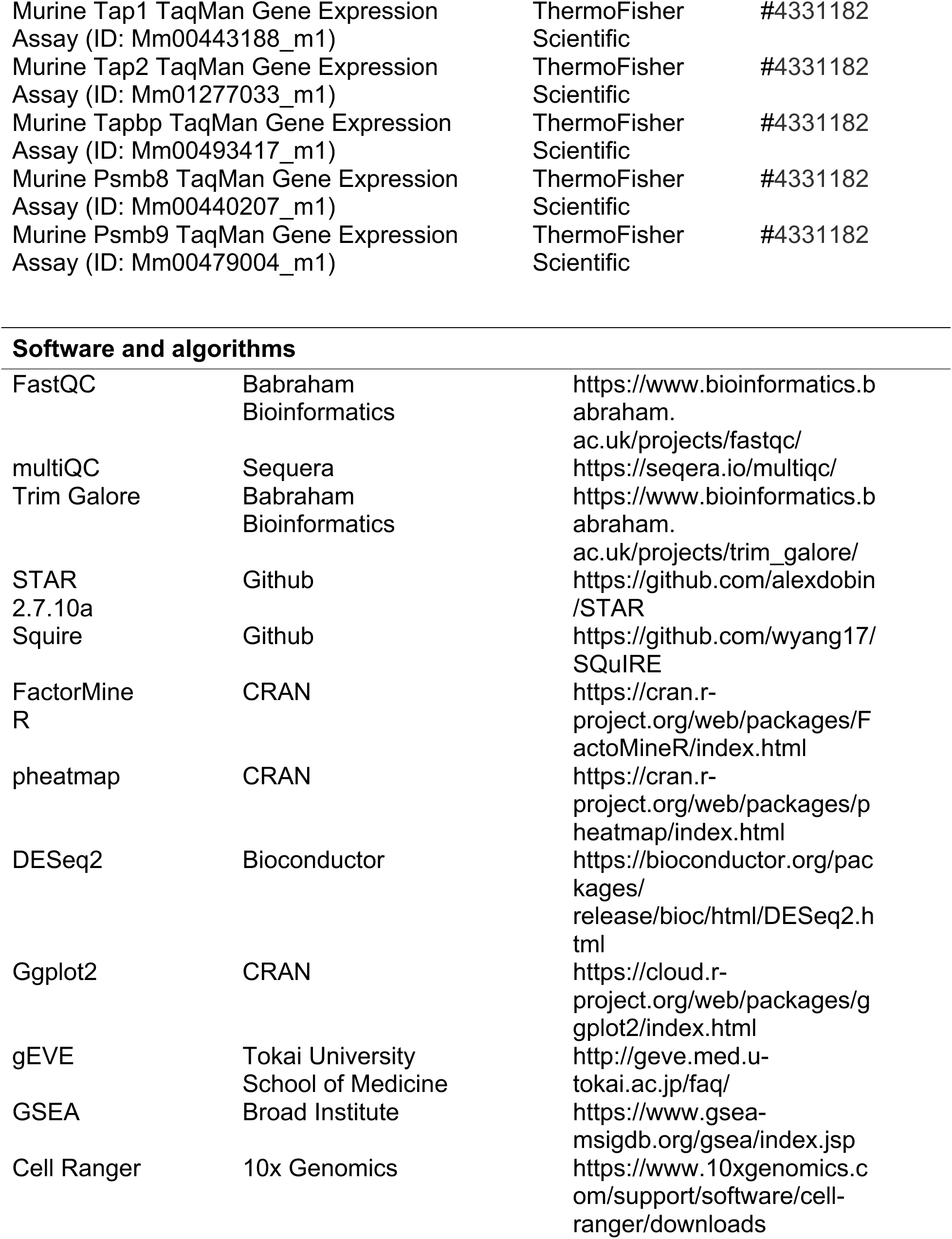
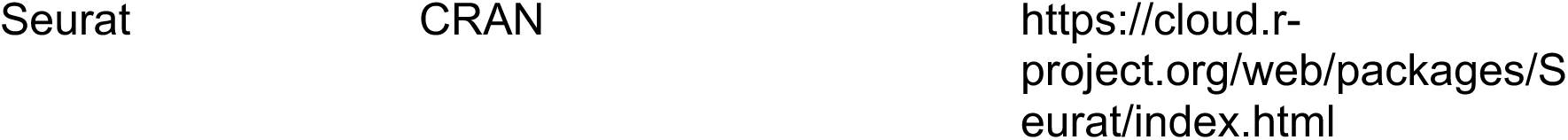
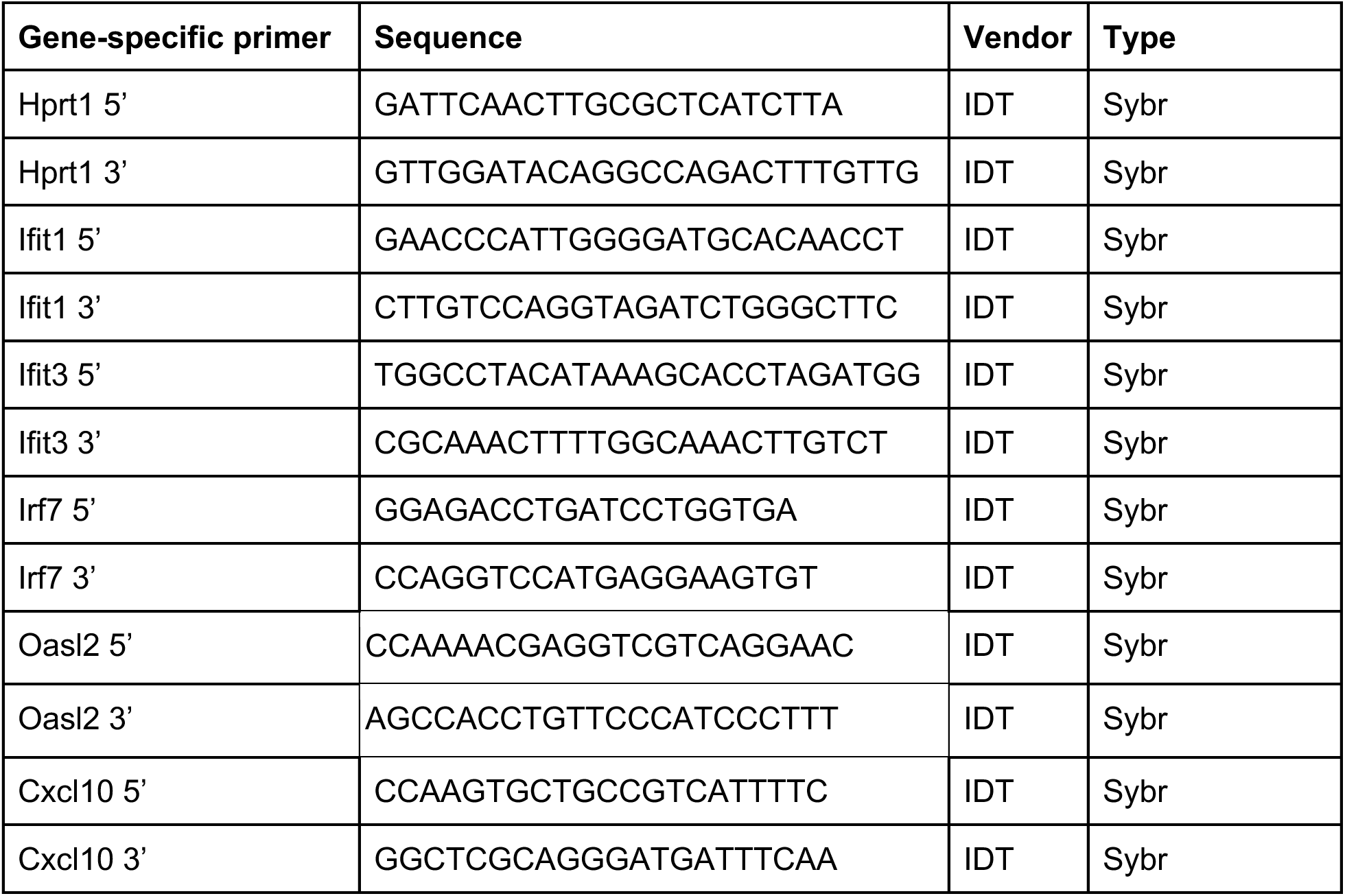

## Declaration of Interest

Y-C.C. is a co-inventor on the patent “T cell receptor derived binding polypeptides” (WO2023/213904). The remaining authors declare no competing interests

## Acknowledgments

This work has been supported by funding from the Icahn School of Medicine, NIH R01AI081848, and U01CA228963 and the Melanoma Research Foundation. Y-C.C. is funded by the Walter Benjamin Fellowship (Project # 578380853) from the German Research Foundation (DFG). R.W. is supported by the Amercian Cancer Society (PF-24-1320972-01-ET).

## References

1 Fan, T. et al. Therapeutic cancer vaccines: advancements, challenges, and prospects. Signal Transduct Target Ther 8, 450 (2023). 10.1038/s41392-023-01674-3

2 Morse, M. A., Gwin, W. R., 3rd & Mitchell, D. A. Vaccine Therapies for Cancer: Then and Now. Target Oncol 16, 121–152 (2021). 10.1007/s11523-020-00788-w

3 Sahin, U. et al. Individualized mRNA vaccines evoke durable T cell immunity in adjuvant TNBC. Nature 651, 1088–1096 (2026). 10.1038/s41586-025-10004-2

4 Sayour, E. J., Boczkowski, D., Mitchell, D. A. & Nair, S. K. Cancer mRNA vaccines: clinical advances and future opportunities. Nat Rev Clin Oncol 21, 489–500 (2024). 10.1038/s41571-024-00902-1

5 Sethna, Z. et al. RNA neoantigen vaccines prime long-lived CD8(+) T cells in pancreatic cancer. Nature 639, 1042–1051 (2025). 10.1038/s41586-024-08508-4

6 Weber, J. S. et al. Individualised neoantigen therapy mRNA-4157 (V940) plus pembrolizumab versus pembrolizumab monotherapy in resected melanoma (KEYNOTE-942): a randomised, phase 2b study. Lancet 403, 632–644 (2024). 10.1016/S0140-6736(23)02268-7

7 Mariathasan, S. et al. TGFbeta attenuates tumour response to PD-L1 blockade by contributing to exclusion of T cells. Nature 554, 544–548 (2018). 10.1038/nature25501

8 Rojas, L. A. et al. Personalized RNA neoantigen vaccines stimulate T cells in pancreatic cancer. Nature 618, 144–150 (2023). 10.1038/s41586-023-06063-y

9 Zaretsky, J. M. et al. Mutations Associated with Acquired Resistance to PD-1 Blockade in Melanoma. N Engl J Med 375, 819–829 (2016). 10.1056/NEJMoa1604958

10 Ravi, V. M. et al. T-cell dysfunction in the glioblastoma microenvironment is mediated by myeloid cells releasing interleukin-10. Nat Commun 13, 925 (2022). 10.1038/s41467-022-28523-1

11 Ott, P. A. & Wu, C. J. Cancer Vaccines: Steering T Cells Down the Right Path to Eradicate Tumors. Cancer Discov 9, 476–481 (2019). 10.1158/2159-8290.CD-18-1357

12 Saxena, M., van der Burg, S. H., Melief, C. J. M. & Bhardwaj, N. Therapeutic cancer vaccines. Nat Rev Cancer 21, 360–378 (2021). 10.1038/s41568-021-00346-0

13 Khan, A. N., Gregorie, C. J. & Tomasi, T. B. Histone deacetylase inhibitors induce TAP, LMP, Tapasin genes and MHC class I antigen presentation by melanoma cells. Cancer Immunol Immunother 57, 647–654 (2008). 10.1007/s00262-007-0402-4

14 Segovia, C. et al. Inhibition of a G9a/DNMT network triggers immune-mediated bladder cancer regression. Nat Med 25, 1073–1081 (2019). 10.1038/s41591-019-0499-y

15 Setiadi, A. F. et al. Epigenetic enhancement of antigen processing and presentation promotes immune recognition of tumors. Cancer Res 68, 9601–9607 (2008). 10.1158/0008-5472.CAN-07-5270

16 Zhou, L., Mudianto, T., Ma, X., Riley, R. & Uppaluri, R. Targeting EZH2 Enhances Antigen Presentation, Antitumor Immunity, and Circumvents Anti-PD-1 Resistance in Head and Neck Cancer. Clin Cancer Res 26, 290–300 (2020). 10.1158/1078-0432.CCR-19-1351

17 Chiappinelli, K. B. et al. Inhibiting DNA Methylation Causes an Interferon Response in Cancer via dsRNA Including Endogenous Retroviruses. Cell 162, 974–986 (2015). 10.1016/j.cell.2015.07.011

18 Reid Cahn, A., Bhardwaj, N. & Vabret, N. Dark genome, bright ideas: Recent approaches to harness transposable elements in immunotherapies. Cancer Cell 40, 792–797 (2022). 10.1016/j.ccell.2022.07.003

19 Roulois, D. et al. DNA-Demethylating Agents Target Colorectal Cancer Cells by Inducing Viral Mimicry by Endogenous Transcripts. Cell 162, 961–973 (2015). 10.1016/j.cell.2015.07.056

20 Stone, M. L. et al. Epigenetic therapy activates type I interferon signaling in murine ovarian cancer to reduce immunosuppression and tumor burden. Proc Natl Acad Sci U S A 114, E10981–E10990 (2017). 10.1073/pnas.1712514114

21 Leonova, K. I. et al. p53 cooperates with DNA methylation and a suicidal interferon response to maintain epigenetic silencing of repeats and noncoding RNAs. Proc Natl Acad Sci U S A 110, E89– 98 (2013). 10.1073/pnas.1216922110

22 Mehdipour, P. et al. Epigenetic therapy induces transcription of inverted SINEs and ADAR1 dependency. Nature 588, 169–173 (2020). 10.1038/s41586-020-2844-1

23 Wu, M. J. et al. Mutant IDH1 inhibition induces dsDNA sensing to activate tumor immunity. Science 385, eadl6173 (2024). 10.1126/science.adl6173

24 Zhao, Y. et al. Transposon-triggered innate immune response confers cancer resistance to the blind mole rat. Nat Immunol 22, 1219–1230 (2021). 10.1038/s41590-021-01027-8

25 Juo, Y. Y., et al. Epigenetic therapy for solid tumors: from bench science to clinical trials. Epigenomics 7, 215–235 (2015). 10.2217/epi.14.73

26 Badamchi-Zadeh, A. et al. Combined HDAC and BET Inhibition Enhances Melanoma Vaccine Immunogenicity and Efficacy. J Immunol 201, 2744–2752 (2018). 10.4049/jimmunol.1800885

27 De Beck, L. et al. Inhibiting Histone and DNA Methylation Improves Cancer Vaccination in an Experimental Model of Melanoma. Front Immunol 13, 799636 (2022). 10.3389/fimmu.2022.799636

28 Hicks, K. C. et al. Cooperative Immune-Mediated Mechanisms of the HDAC Inhibitor Entinostat, an IL15 Superagonist, and a Cancer Vaccine Effectively Synergize as a Novel Cancer Therapy. Clin Cancer Res 26, 704–716 (2020). 10.1158/1078-0432.CCR-19-0727

29 Kim, V. M. et al. Neoantigen-based EpiGVAX vaccine initiates antitumor immunity in colorectal cancer. JCI Insight 5 (2020). 10.1172/jci.insight.136368

30 Lee, S. Y. et al. Histone deacetylase inhibitor AR-42 enhances E7-specific CD8(+) T cell-mediated antitumor immunity induced by therapeutic HPV DNA vaccination. J Mol Med (Berl) 91, 1221–1231 (2013). 10.1007/s00109-013-1054-9

31 Holmgren, A. M., Miller, K. D., Cavanaugh, S. E. & Rall, G. F. Bst2/Tetherin Is Induced in Neurons by Type I Interferon and Viral Infection but Is Dispensable for Protection against Neurotropic Viral Challenge. J Virol 89, 11011–11018 (2015). 10.1128/JVI.01745-15

32 Bennett, D. C., Cooper, P. J. & Hart, I. R. A line of non-tumorigenic mouse melanocytes, syngeneic with the B16 melanoma and requiring a tumour promoter for growth. Int J Cancer 39, 414–418 (1987). 10.1002/ijc.2910390324

33 Nakano, M. et al. Type I interferon induces CX3CL1 (fractalkine) and CCL5 (RANTES) production in human pulmonary vascular endothelial cells. Clin Exp Immunol 170, 94–100 (2012). 10.1111/j.1365-2249.2012.04638.x

34 Parekh, N. J. et al. Type I interferon-dependent CCL4 is induced by a cGAS/STING pathway that bypasses viral inhibition and protects infected tissue, independent of viral burden. PLoS Pathog 15, e1007778 (2019). 10.1371/journal.ppat.1007778

35 Sulc, P. et al. Repeats mimic pathogen-associated patterns across a vast evolutionary landscape. Cell Genom 5, 101011 (2025). 10.1016/j.xgen.2025.101011

36 Sun, S. et al. Cancer cells restrict immunogenicity of retrotransposon expression via distinct mechanisms. Immunity 57, 2879–2894 e2811 (2024). 10.1016/j.immuni.2024.10.015

37 Baldwin, E. T. et al. Structures, functions and adaptations of the human LINE-1 ORF2 protein. Nature 626, 194–206 (2024). 10.1038/s41586-023-06947-z

38 Dai, L., Huang, Q. & Boeke, J. D. Effect of reverse transcriptase inhibitors on LINE-1 and Ty1 reverse transcriptase activities and on LINE-1 retrotransposition. BMC Biochem 12, 18 (2011). 10.1186/1471-2091-12-18

39 Nakagawa, S. & Takahashi, M. U. gEVE: a genome-based endogenous viral element database provides comprehensive viral protein-coding sequences in mammalian genomes. Database (Oxford) 2016 (2016). 10.1093/database/baw087

40 Finnigan, J. P. et al. Structural basis for self-discrimination by neoantigen-specific TCRs. Nat Commun 15, 2140 (2024). 10.1038/s41467-024-46367-9

41 Karekar, N. et al. Protocol for the development of mRNA lipid nanoparticle vaccines and analysis of immunization efficiency in mice. STAR Protoc 5, 103087 (2024). 10.1016/j.xpro.2024.103087

42 McCarron, M. J. et al. Cross-competition shapes CD8+ T cell hierarchies and differentiation after RNA vaccination. bioRxiv, 2025.2010.2026.684631 (2025). 10.1101/2025.10.26.684631

43 Ishak, C. A. et al. Chronic Viral Mimicry Induction following p53 Loss Promotes Immune Evasion. Cancer Discov 15, 793–817 (2025). 10.1158/2159-8290.CD-24-0094

44 Svensson-Arvelund, J. et al. Expanding cross-presenting dendritic cells enhances oncolytic virotherapy and is critical for long-term anti-tumor immunity. Nat Commun 13, 7149 (2022). 10.1038/s41467-022-34791-8

45 Mestrallet, G. et al. Targeting neoantigens conserved across organs and species overcomes tumor immune escape. bioRxiv (2025). 10.1101/2025.09.25.678519

46 Yadav, M. et al. Predicting immunogenic tumour mutations by combining mass spectrometry and exome sequencing. Nature 515, 572–576 (2014). 10.1038/nature14001

47 Bill, R. et al. CXCL9:SPP1 macrophage polarity identifies a network of cellular programs that control human cancers. Science 381, 515–524 (2023). 10.1126/science.ade2292

48 Wrangle, J. et al. Alterations of immune response of Non-Small Cell Lung Cancer with Azacytidine. Oncotarget 4, 2067–2079 (2013). 10.18632/oncotarget.1542

49 Dhir, A. et al. Mitochondrial double-stranded RNA triggers antiviral signalling in humans. Nature 560, 238–242 (2018). 10.1038/s41586-018-0363-0

50 West, A. P. et al. Mitochondrial DNA stress primes the antiviral innate immune response. Nature 520, 553–557 (2015). 10.1038/nature14156

51 Kilian, M. et al. MHC class II-restricted antigen presentation is required to prevent dysfunction of cytotoxic T cells by blood-borne myeloids in brain tumors. Cancer Cell 41, 235–251 e239 (2023). 10.1016/j.ccell.2022.12.007

52 Reggio, A., Fuoco, C., Deodati, R. & Palma, A. SPP1 macrophages across diseases: A call for reclassification? FASEB J 39, e70448 (2025). 10.1096/fj.202403227R

53 Bowling, E. A. et al. Spliceosome-targeted therapies trigger an antiviral immune response in triple-negative breast cancer. Cell 184, 384–403 e321 (2021). 10.1016/j.cell.2020.12.031

54 Cortesi, A. et al. Activation of endogenous retroviruses and induction of viral mimicry by MEK1/2 inhibition in pancreatic cancer. Sci Adv 10, eadk5386 (2024). 10.1126/sciadv.adk5386

55 Rosenberg, L. & Vabret, N. Viral mimicry in cancer therapy. Trends Cancer 11, 1185–1202 (2025). 10.1016/j.trecan.2025.08.010

56 Bever, K. M. et al. A feasibility study of combined epigenetic and vaccine therapy in advanced colorectal cancer with pharmacodynamic endpoint. Clin Epigenetics 13, 25 (2021). 10.1186/s13148-021-01014-8

57 Griffiths, E. A. et al. NY-ESO-1 Vaccination in Combination with Decitabine Induces Antigen-Specific T-lymphocyte Responses in Patients with Myelodysplastic Syndrome. Clin Cancer Res 24, 1019–1029 (2018). 10.1158/1078-0432.CCR-17-1792

58 Holmberg-Thyden, S. et al. Epigenetic therapy in combination with a multi-epitope cancer vaccine targeting shared tumor antigens for high-risk myelodysplastic syndrome - a phase I clinical trial. Cancer Immunol Immunother 71, 433–444 (2022). 10.1007/s00262-021-02993-6

59 Odunsi, K. et al. Epigenetic potentiation of NY-ESO-1 vaccine therapy in human ovarian cancer. Cancer Immunol Res 2, 37–49 (2014). 10.1158/2326-6066.CIR-13-0126

60 Goodyear, O. et al. Induction of a CD8+ T-cell response to the MAGE cancer testis antigen by combined treatment with azacitidine and sodium valproate in patients with acute myeloid leukemia and myelodysplasia. Blood 116, 1908–1918 (2010). 10.1182/blood-2009-11-249474

61 Li, H. et al. Immune regulation by low doses of the DNA methyltransferase inhibitor 5-azacitidine in common human epithelial cancers. Oncotarget 5, 587–598 (2014). 10.18632/oncotarget.1782

62 Li, Z. et al. 5-aza-2’-deoxycytidine (DAC) treatment induces the MAGE-A10 expression and improves the cytotoxicity of MAGE-A10-specific CTLs in lung cancer cells. Transl Cancer Res 9, 1235–1245 (2020). 10.21037/tcr.2020.01.10

63 Loriot, A., De Plaen, E., Boon, T. & De Smet, C. Transient down-regulation of DNMT1 methyltransferase leads to activation and stable hypomethylation of MAGE-A1 in melanoma cells. J Biol Chem 281, 10118–10126 (2006). 10.1074/jbc.M510469200

64 Siebenkas, C. et al. Inhibiting DNA methylation activates cancer testis antigens and expression of the antigen processing and presentation machinery in colon and ovarian cancer cells. PLoS One 12, e0179501 (2017). 10.1371/journal.pone.0179501

65 Ghoneim, H. E. et al. De Novo Epigenetic Programs Inhibit PD-1 Blockade-Mediated T Cell Rejuvenation. Cell 170, 142–157 e119 (2017). 10.1016/j.cell.2017.06.007

66 Loo Yau, H., et al. DNA hypomethylating agents increase activation and cytolytic activity of CD8(+) T cells. Mol Cell 81, 1469–1483 e1468 (2021). 10.1016/j.molcel.2021.01.038

67 Schietinger, A. et al. Tumor-Specific T Cell Dysfunction Is a Dynamic Antigen-Driven Differentiation Program Initiated Early during Tumorigenesis. Immunity 45, 389–401 (2016). 10.1016/j.immuni.2016.07.011

68 Chen, R., Ishak, C. A. & De Carvalho, D. D. Endogenous Retroelements and the Viral Mimicry Response in Cancer Therapy and Cellular Homeostasis. Cancer Discov 11, 2707–2725 (2021). 10.1158/2159-8290.CD-21-0506

69 Zhou, Y. et al. Oncogenic KRAS drives immunosuppression of colorectal cancer by impairing DDX60-mediated dsRNA accumulation and viral mimicry. Sci Immunol 9, eado8758 (2024). 10.1126/sciimmunol.ado8758

70 Andrews, S. FastQC: A Quality Control Tool for High Throughput Sequence Data, <https://www.bioinformatics.babraham.ac.uk/projects/fastqc/> (2010).

71 Krueger, F., James, F., Ewels, P., Afyounian, E. & Schuster-Boeckler, B. FelixKrueger/TrimGalore, 2021).

72 Yang, W. R., Ardeljan, D., Pacyna, C. N., Payer, L. M. & Burns, K. H. SQuIRE reveals locus-specific regulation of interspersed repeat expression. Nucleic Acids Res 47, e27 (2019). 10.1093/nar/gky1301

73 Griffin, G. K. et al. Epigenetic silencing by SETDB1 suppresses tumour intrinsic immunogenicity. Nature 595, 309–314 (2021). 10.1038/s41586-021-03520-4

74 Dolton, G. et al. More tricks with tetramers: a practical guide to staining T cells with peptide-MHC multimers. Immunology 146, 11–22 (2015). 10.1111/imm.12499

75 Mestrallet, G. et al. Reprogramming T cell-myeloid crosstalk overcomes immune resistance in colorectal cancer. Cell Rep Med 7, 102786 (2026). 10.1016/j.xcrm.2026.102786

