## Supplemental Table 1 for "Viral mimicry licenses mRNA cancer vaccine efficacy"

| **Responders** | |
|---|---|
| Busulfan | Idarubicin hydrochloride |
| Thioguanine | Epirubicin hydrochloride |
| Mercaptopurine | Mitoxantrone |
| Mechlorethamine hydrochloride | Fludarabine phosphate |
| Thiotepa | Carmustine |
| Melphalan hydrochloride | Topotecan hydrochloride |
| Triethylenemelamine | Irinotecan hydrochloride |
| Pipobroman | Docetaxel |
| Mitomycin | Vorinostat |
| Floxuridine | Ixabepilone |
| Uracil Mustard | Olaparib |
| Vinblastine sulfate | Pralatrexate |
| Cytarabine hydrochloride | Niraparib hydrochloride |
| Vincristine sulfate | Pemetrexed, Disodium salt, Heptahydrate |
| Trifluridine | Lenvatinib |
| Lomustine | Rucaparib phosphate |
| Daunorubicin hydrochloride | Crizotinib |
| Azacitidine | Axitinib |
| Teniposide | Carfilzomib |
| Doxorubicin hydrochloride | Belinostat |
| Paclitaxel | Panobinostat |
| Decitabine | Plerixafor |
| Etoposide | Cabazitaxel |
| Dexrazoxane | Ibrutinib |
| Carboplatin | Dabrafenib mesylate |
| Valrubicin | ARRY-380 |
| Ribociclib | Venetoclax |
| Gilteritinib | Talazoparib |
| Avapritinib | Duvelisib |

**Table S1:** List of drugs tested that activate a cancer-intrinsic type I interferon response in B16
